# Patient-derived retinal organoids reveal synaptic, photoreceptor, and metabolic alterations in ITM2B-related retinal dystrophy

**DOI:** 10.64898/2026.12.28.777102

**Authors:** Tasnim Ben yacoub, Juliette Wohlschlegel, Camille Letellier, Vincenzo Degaetano, Sannah Zroug, Polina Filchak, Andrea Amprou, Salvatore Azzollini, Tual Monfort, Julien Navarro, Anaïs Potey, Kate Grieve, Olivier Goureau, Christina Zeitz, Isabelle Audo

## Abstract

Inherited retinal dystrophies (IRDs) are a genetically diverse group of disorders affecting retinal structure and function. A novel missense variant in *ITM2B* (*BRI2*), associated with an atypical IRD, was identified in a family presenting with early onset retinal ganglion cell loss and secondary photoreceptor degeneration. To investigate the variant’s effects, retinal organoids were derived from induced pluripotent stem cells obtained from a patient, an unaffected individual from the same family, and a CRISPR/Cas9-corrected line. Structural analyses of retinal organoids revealed disorganization of the retinal layers in the presence of the *ITM2B* variant, particularly in the outer plexiform layer, and a downregulation of key synaptic and photoreceptor genes on transcriptomic studies. Patient derived retinal organoids also exhibited mitochondrial dysfunction correlated with a lower mitochondrial activity, reactive gliosis, with an upregulation of GFAP and metabolic stress markers. CRISPR/Cas9-edited organoids showed rescue of retinal structure, gene expression and metabolic cell activity. This study highlights the role of ITM2B in retinal development and suggests that variant correction can alleviate key defects.

## INTRODUCTION

Inherited retinal dystrophies (IRDs) are a group of degenerative retinal disorders affecting retinal structure and function. With a prevalence of approximately one in 3,350 individuals (Daiger, Bowne et Sullivan, 2007) worldwide, this family of disorders is characterized by a significant genetic and clinical heterogeneity. To date, nearly 300 genes have been associated with IRDs. Variants in these genes primarily impair proteins essential for photoreceptor (PR) cells or retinal pigment epithelium (RPE) but may also impact other retinal cell types, including retinal ganglion cells (RGCs), bipolar cells (BCs), and Müller glia cells (MGCs) (Henderson, 2020).

In 2014, our group identified a novel autosomal dominant retinal dystrophy (RD) in a large pedigree (Audo *et al*., 2014). This novel RD combines an early loss of RGCs, an electronegative full-field electroretinogram (ERG) indicative of post-phototransduction dysfunction with possible additional cone PR dysfunction and an increased reflectivity of the inner retinal layers on Optical Coherence Tomography (OCT), suggestive of material accumulation (Audo *et al*., 2014) (Nassisi *et al*., 2021). Whole exome sequencing in this family identified a missense variant, c.782A>C (RD variant), in *ITM2B,* which encodes Integral Transmembrane Protein 2B (ITM2B, alias BRI2) leading to an amino acid substitution in the C-terminal region of the corresponding protein. Neither this variant nor the gene had previously been associated with a retinal dystrophy, and the biological function of ITM2B in the retina remains poorly understood.

ITM2B is a transmembrane protein processed by several proteases in the Golgi apparatus and the plasma membrane, leading to the release of the C-terminal BRI23 peptide (Kim *et al*., 2002). BRI23 has been linked to several autosomal dominant familial dementias, including Danish dementia (FDD), British dementia (FBD), Chinese dementia (FCD), and recently Korean dementia (FKD) (Vidal *et al*., 1999, 2000; Liu *et al*., 2021; Rhyu *et al*., 2023). Genetic variants underlying these familial dementias are all leading to a longer form of BRI23, resulting in amyloid-like aggregate formation in the brain. In ITM2B-related RD (ITM2B-RD) however, the missense variant leads to the substitution of glutamate at position 261 with alanine, which does not lead to a longer peptide but, instead induces a conformational change in BRI23’s secondary structure (Nassisi *et al*., 2021).

To further understand the impact of this variant in the retina and its contribution to retinal degeneration in patients, induced pluripotent stem cells (iPSCs) were generated from patient fibroblasts carrying the ITM2B missense variant (ITM2B-mut lines) and an unaffected sibling (Ctrl lines) (Wohlschlegel *et al*., 2019). Additionally, CRISPR-Cas9-edited isogenic control cell lines were developed from the patient’s iPSCs, generating a new iPSC cell line with the same genetic background but with the corrected variant (Iso-Ctrl) (Ben Yacoub *et al*., 2023).

In this study, the three iPSC lines (ITM2B-mut, Ctrl, and Iso-Ctrl) were differentiated in retinal organoids (ROs) to investigate disease pathophysiology. We assessed cellular phenotypes of the different ROs through histological and immunostaining experiments and evaluated the metabolic activity of these ROs using dynamic full-field optical coherence tomography (D-FFOCT), a label free and non-invasive imaging technique. In addition, we performed transcriptomic analysis using bulk RNA-sequencing to identify dysregulated pathways.

## RESULTS

### 1. ITM2B-mut ROs display bipolar cell layer and synaptic disorganization

The iPSCs carrying ITM2B-RD variant (ITM2B-mut), as well as the Ctrl and Iso-Ctrl cell lines were differentiated into pseudo-laminated ROs (Rodrigues *et al*., 2022) for phenotypic characterization. Immunostainings on tissue sections were performed at various stages of maturation. At 60 days of differentiation (D60), we identified RGCs and PR precursors using antibodies against RBPMS and CRX respectively. PR precursors were localized in the outermost layer of the ROs, corresponding to the presumptive outer nuclear layer (ONL) (Rodrigues *et al*., 2022) while RGCs were predominantly situated in the inner layers (Figure 1A). A disorganization of the RGC layers was apparent in the ITM2B-mut organoids when compared to the Ctrl and Iso-Ctrl counterparts. In ITM2B-mut, CRX and RBPMS staining appeared intermixed in all cellular layers (Figure 1B). Given the reported dysfunction of the inner retina in ITM2B-RD patients, we subsequently assessed BCs and the synaptic markers of ribbon synapses from the outer plexiform layer (OPL). At 200 days, BCs formed a well-defined nuclear layer, as indicated by co-localization of VSX2 and PKCα markers in the Ctrl and Iso-Ctrl organoids. Conversely, the ITM2B-mut ROs presented a less organized and unstructured BC layer. However, quantification of VSX2-positive cells revealed no significant disparities of BCs across the three groups of ROs (Figure 1C). In the presence of *ITM2B* variant, OPL staining for ribbon synapses using Ribeye and Bassoon antibodies, appeared less organized than Ctrl and Iso-Ctrl where punctate layers were observed between PRs and BCs (Figure 1B). Quantitative analysis of co-localization revealed no significant difference in the density of ribbon synapses among the conditions (Figure 1C). At 120 days, amacrine and horizontal cells (ACs and HCs) were labelled using anti-AP-2/PAX6 and anti-LHX1/PAX6 antibodies, respectively. While AP-2 positive cells exhibited a layered organization in the inner nuclear layer (INL) of Ctrl and Iso-Ctrl organoids, there were irregularly structured in the ITM2B-mut ROs. Anti-LHX1 staining was weak for both the ITM2B-mut and Iso-Ctrl conditions, whereas it was clearly present in the Ctrl (Figure 1B). To asses MGC morphology, vimentin-positive cells were identified and no significant difference was observed between ITM2B-mut, Ctrl and Iso-Ctrl (Figure 1B). Together, these observations shed light on retinal disorganization induced by the ITM2B-RD variant that is restored in the CRISPR-edited ROs.

**Figure 1.**
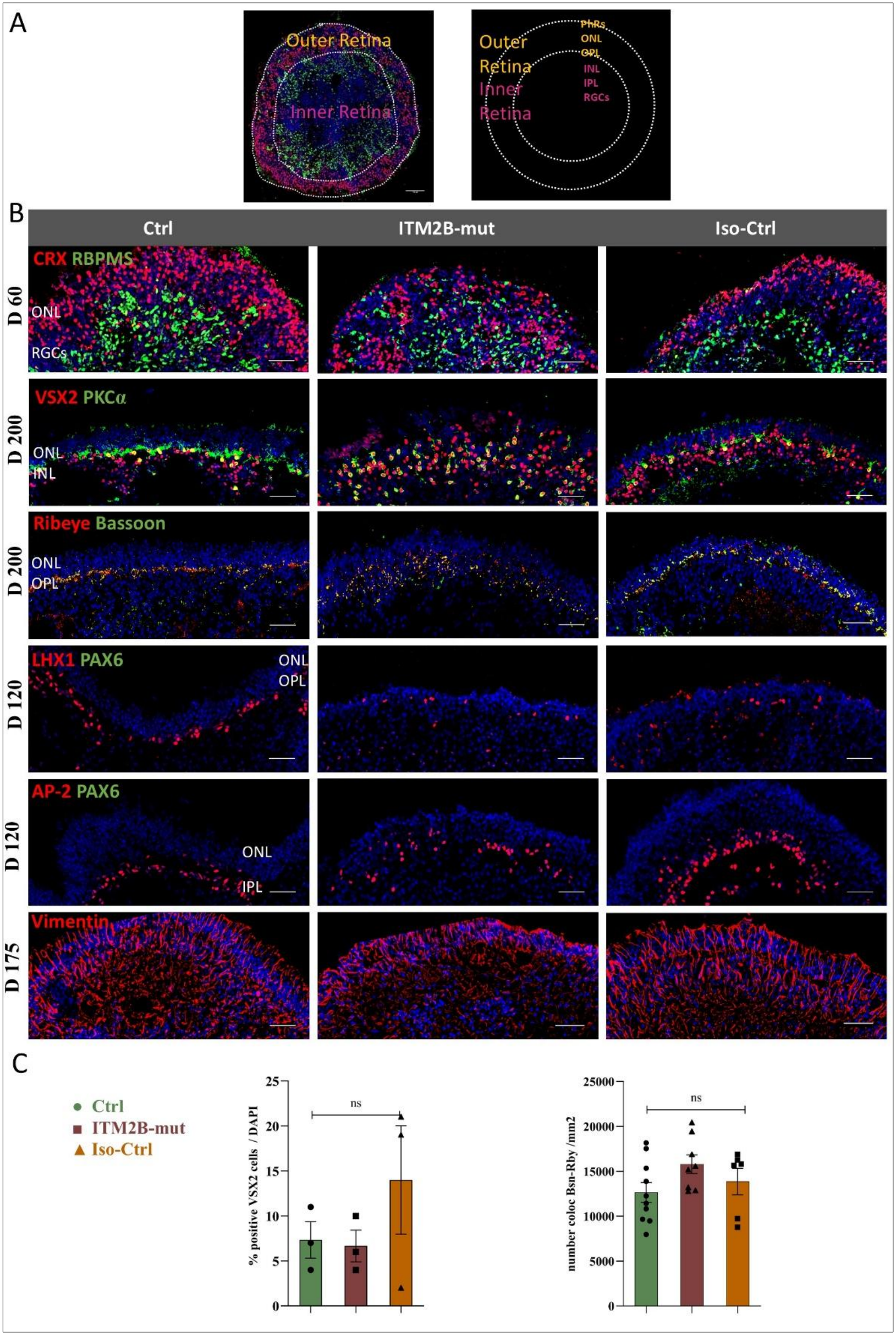
Structural characterization of ITM2B-mut ROs. **A.** Schematic representation of RO segmentation. **B**. Immunostaining of Ctrl, Iso-Ctrl, and ITM2B-mut ROs sections at different maturation stages (D60, D120, D200) using markers for PR progenitors (CRX), RGCs (RBMPS), HCs (LHX1 and PAX6), ACs (AP-2 and PAX6), BCs (VSX2 and PKCα), Müller glial cells (Vimentin) and ribbon synapses (Bassoon and Ribeye). Nuclei are counterstained with DAPI (blue) (Scale bars: 100µm). **C**. The bar plots illustrate the percentage of VSX2-positive cells and the co-localization of Bassoon and Ribeye staining, normalized to DAPI, across the three conditions. Values represent the mean ± SEM with n≥3 organoids at different differentiations per condition (each dot represents one area of the organoids).

To explore the localization and expression of ITM2B and its peptide BRI23 in ROs, we conducted immunostaining against BRI23. The BRI23 peptide is present in the PR layer as well as in the (OPL) across all three conditions analyzed (Ctrl, ITM2B-mut, and Iso-Ctrl), with no major differences in expression. Nevertheless, in the ITM2B-mut condition, the staining appears disorganized in the outer layers, likely reflecting lamination defects associated with the ITM2B-RD pathology. ITM2B-RD variant does not affect ITM2B cellular localization (Sup data 1).

Western blot experiments revealed no significant differences in ITM2B protein levels between ITM2B-mut, Ctrl and Iso-Ctrl (Sup data 1). Quantitative analysis of *ITM2B* expression levels over time (from D40 to D120) confirmed a stable expression pattern in both Ctrl and ITM2B-mut ROs with no significant difference between the two conditions (Sup data 1).

To evaluate apoptosis over time in ROs, cleaved Caspase-3 staining was performed. As anticipated, a peak of apoptosis was identified around D90, corresponding to the timing of RGCs degeneration (Reichman *et al*., 2014; Zhong *et al*., 2014). No statistically significant difference in apoptotic marker levels was observed at D60, D90, D170, or D200 between ITM2B-mut, Ctrl and Iso-Ctrl (Sup data 2) suggesting that *ITM2B* variant do not increase cell death observed in ROs.

### 2. ITM2B-mut ROs display photoreceptor alterations

Given that we found a retinal disorganization in ITM2B-mut ROs, we next investigated the morphology and organization of the presumptive PRs layer in ITM2B-mut compared to Iso-Ctrl ROs (Figure 2). At D175, ITM2B-mut and Iso-Ctrl organoids exhibited a brush-like layer of small cilia at their external surfaces corresponding to the outer (OS) and inner (IS) segment-like structures from the PRs (Figure 2A and 2B). Brightfield images were captured to measure and compare lengths of these structures. We measured the lengths of the cilia and the thickness of the ONL, standardizing these measurements by the diameter of the ROs for both conditions. A decrease in the length of IS/OS was observed in the ITM2B-mut ROs (Figure 2C). The measurement of PR length, represented by combined IS/OS and ONL, also indicated a reduction in the ITM2B-mut ROs. To determine whether this reduction results from smaller IS/OS or from a general size reduction of the entire photoreceptor cells, we measured the IS/OS length reported to the ONL and did not notice significant differences. Thus, the observed decrease in length is likely attributable to a general shrinking of the PRs than solely a reduction in IS/OS size.

**Figure 2.**
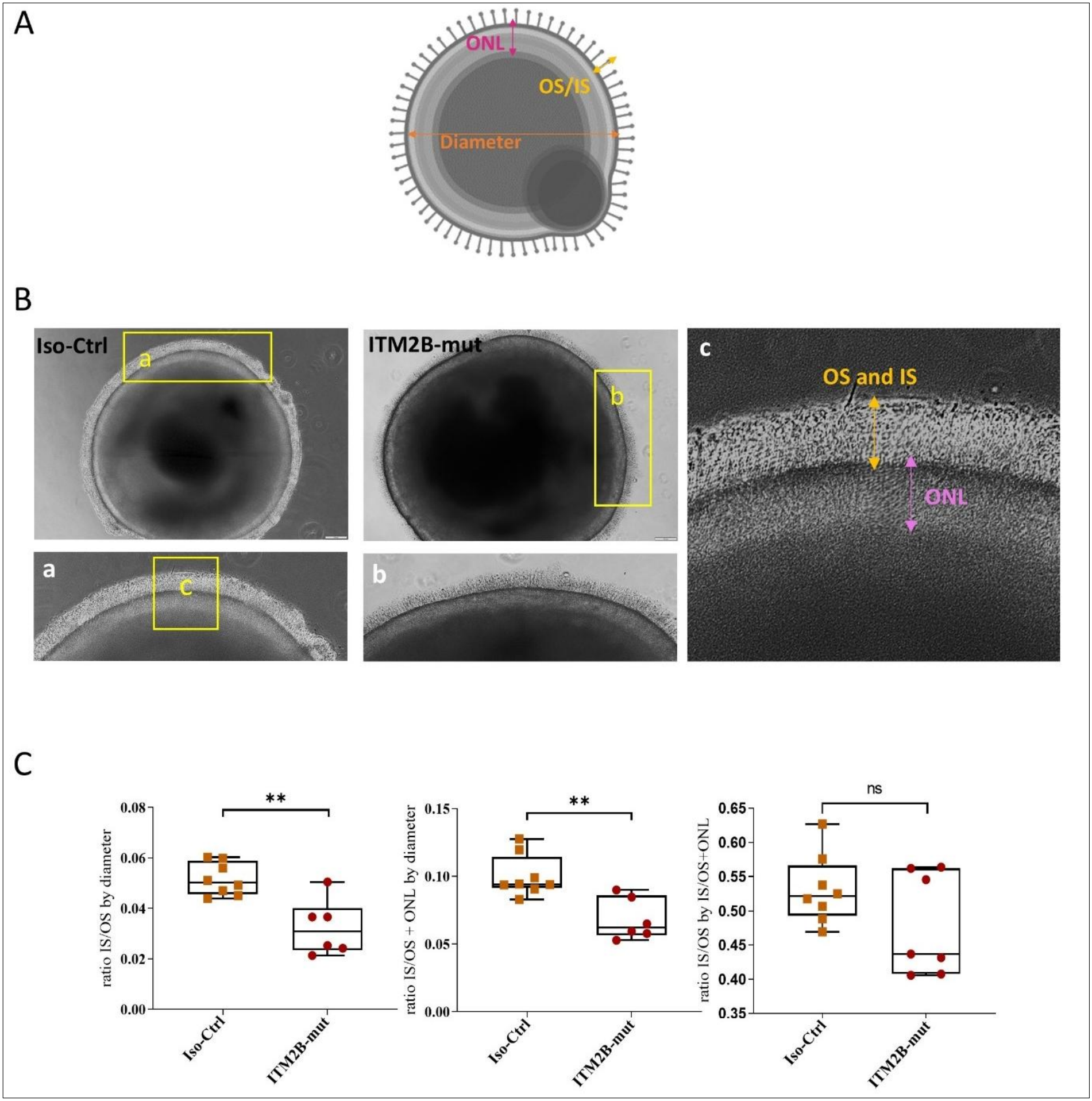
Outer and inner segment (IS/OS) measurement revealed a decreased size of ITM2B-mut PRs compared to Iso-Ctrl. **A**. Schematic representation of the RO structure, focusing on the outer nuclear layer (ONL) and the external cilia, which represent the inner and outer segments (IS/OS) of photoreceptors. **B**. Brightfield images of ITM2B-mut and Iso-Ctrl ROs, with zoomed-in views of the outer layers (a and b). **C**. Quantitative comparisons of D175 RO structural measurements: a. IS/OS length normalized to RO diameter. b. Combined IS/OS and ONL length relative to RO diameter. c. IS/OS length normalized to ONL size. Values represent the mean ± SD, with n ≥ 6 organoids at different differentiations per condition. Statistical significance was assessed using the Wilcoxon Mann-Whitney test (**P < 0.01).

### 3. ITM2B-mut ROs show loss of rhodopsin staining and altered cone morphology

To further explore the size differences observed in IS/OS structures, immunostaining of PRs was performed (Figure 3B). Rhodopsin staining at D175 and D200 was clearly visible in Ctrl and Iso-Ctrl ROs, but absent in ITM2B-mut ROs (Figure 3B). To determine whether the absence of these structures associated with the ITM2B variant, resulted from impaired maturation of OS-like structures or from rod degeneration, immunostaining for rhodopsin and NRL (markers of rods and rod precursors) was performed at an early stage of rod development (D120). At this developmental stage, rhodopsin was mainly localized to the cell body, likely reflecting the incomplete maturation of OS-like structures (Araki, 1984). Interestingly, no rhodopsin staining was detected in ITM2B-mut ROs at D120 or D200 (Figure 3B). The presence of rhodopsin-positive cells in ITM2B-Iso ROs indicates that the ITM2B variant is responsible for their absence in ITM2B-mut ROs. No difference was observed in the number of NRL-positive cells among the conditions. However, statistical analysis revealed that the number of rods in ITM2B-mut ROs was nearly zero at D200 (Figure 3C). Given that anti-NRL staining labels both immature and mature rods, and showed no significant difference among conditions, these results suggest that ITM2B-mut ROs exhibit defective rod maturation rather than a deficiency of rod progenitors.

**Figure 3.**
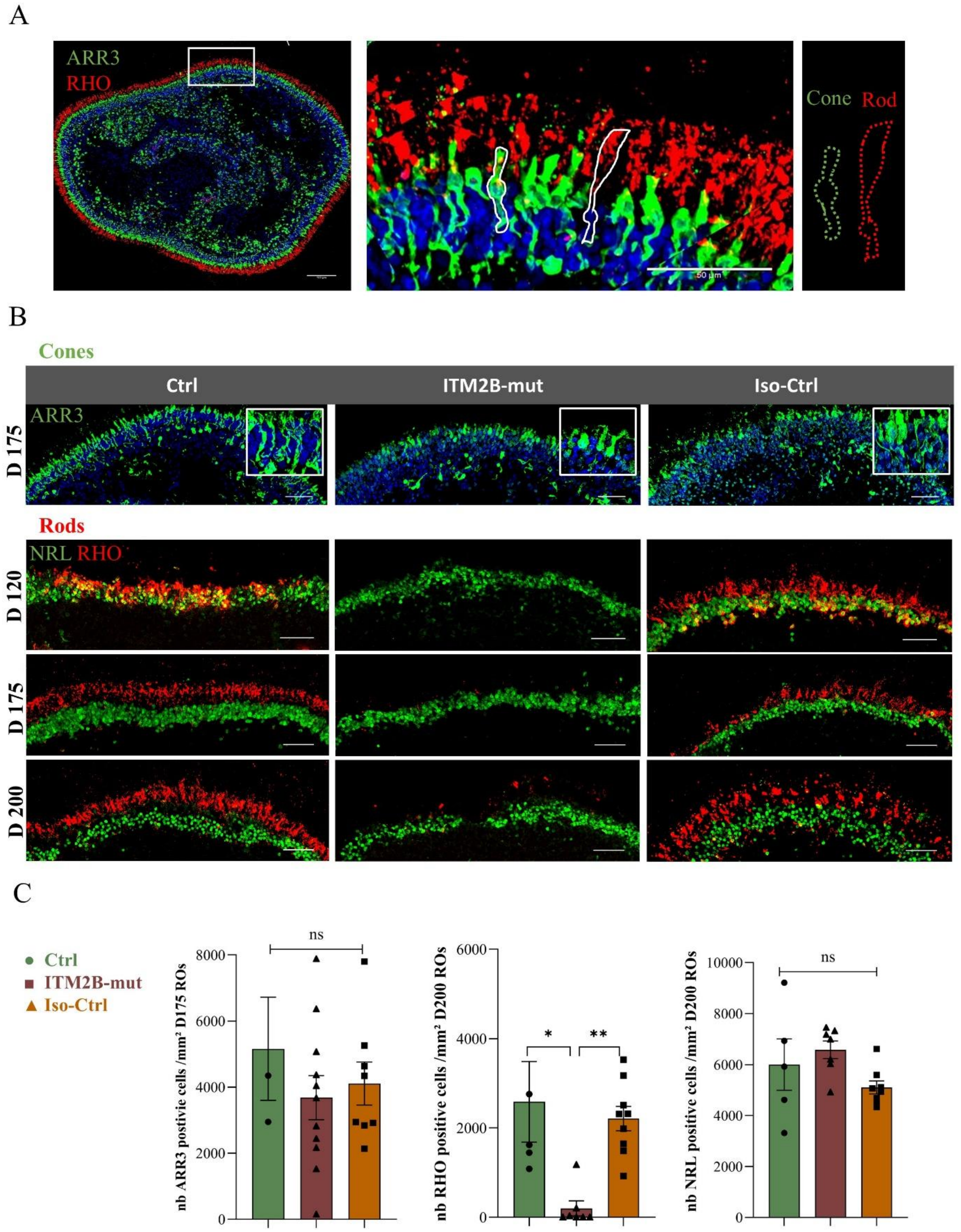
ITM2B-RD variant impairs rod photoreceptor maturation in ROs. **A.** Immunostaining of a Ctrl RO section using cone (ARR3) and rod (RHO) markers, highlighting photoreceptor morphology. **B.** Immunostaining of mature and immature rod photoreceptors (PRs) using NRL (immature + mature rods) and RHO (mature rods) markers at D120, D175, and D 200 post differentiation in Ctrl, Iso-Ctrl, and ITM2B-mut ROs. **C.** Quantitative analysis of ARR3, NRL, and RHO staining at D200. ARR3-positive cells were normalized to total DAPI counts, while NRL and RHO-positive cells were quantified relative to the RO area. Statistical significance was determined using the Wilcoxon Mann-Whitney test (**P < 0.01). Data are presented as mean ± SD, with n ≥ 6 regions of interest (ROI) selected from n = 3 ROs at different differentiations passages per condition. Scale bars: 100 µm and 50 µm.

A well-organized ONL with ARR3-positive cones was seen for the three conditions with no significant differences in cone numbers (Figure 3B and 3C). However, in ITM2B-mut ROs, cone morphology seemed altered, with a circular shape and ill-defined synaptic terminals, compared to the elongated cone morphology highlighting OS- and IS-like structures and synaptic terminals in Ctrl and Iso-Ctrl ROs (Figure 3B). Counts of cones, rods and NRL-positive cells were normalized to the RO area.

Together, these findings indicate that the ITM2B-RD variant leads to defective rod maturation and an altered cone morphology in ROs.

### 4. ITM2B-mut ROs show differential transcriptomic profile

To understand the transcriptional changes associated with the ITM2B-RD variant, we analyzed the bulk RNA sequencing profiles of ROs from ITM2B-mut, Ctrl and Iso-Ctrl ROs at 200 days of maturation, absence of mature rods at this time point. Samples were categorized based on their gene expression patterns using principal component analysis (PCA), as illustrated in Figure 4A. The PCA revealed that the first principal component (PC1) accounted for the highest variance, clearly distinguishing ITM2B-mut from both Ctrl and Iso-Ctrl. Notably, Iso-Ctrl ROs exhibited a transcriptomic profile that closely resembles that of Ctrl ROs. This observation is further supported by the heatmap analysis, which indicates similar differential expression patterns between Ctrl and Iso-Ctrl samples compared to ITM2B-mut (Figure 4B). A comparative analysis between ITM2B-mut and Iso-Ctrl revealed a total of 914 differentially expressed genes (DEGs), of which 426 were upregulated and 488 were downregulated genes (Figure 4C and Sup data 3 and 4). When DEGs were compared between Ctrl and Iso-Ctrl ROs, their expression profiles were similar (Figure 4D). The volcano plot highlighted several downregulated genes in ITM2B-mut ROs implicated in both cone and rod PR function. On the other hand, upregulated genes were predominantly associated with cellular differentiation and stress responses. Among the highly up-regulated genes in ITM2B-mut were markers associated with Müller glia, including Clusterin (*CLU*) and Glial Fibrillary Acidic Protein (*GFAP*), a known biomarker for Müller reactivity following injury. In addition, the transcription factor *NeuroD4*, predominantly expressed in BCs (Lukowski *et al*., 2019), was significantly upregulated in ITM2B-mut ROs compared to controls.

**Figure 4.**
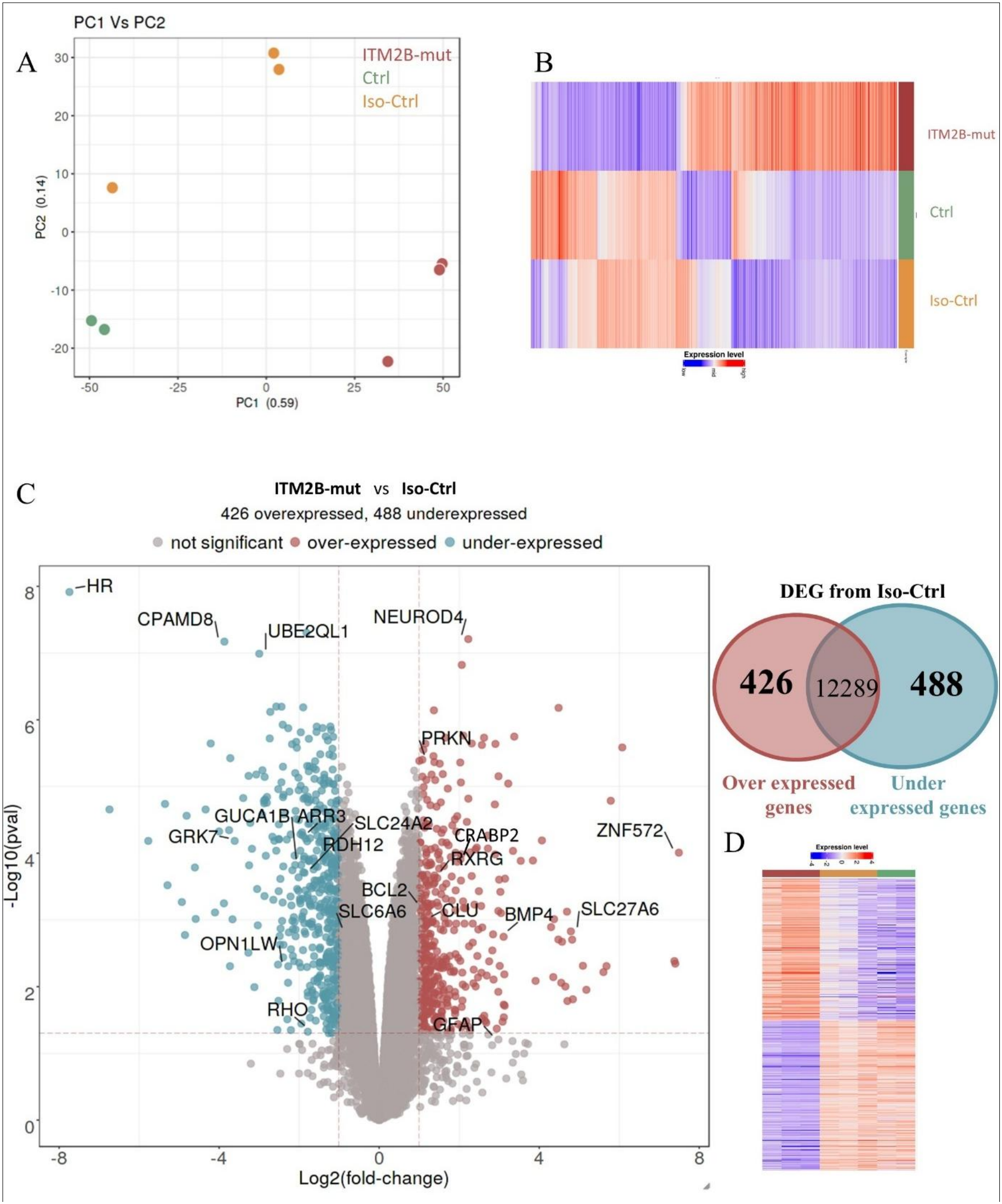
Bulk RNA-sequencing reveals distinct transcriptomic profiles in ITM2B-mut compared to Ctrl and Iso-Ctrl ROs. A. Principal component analysis (PCA) plot showing the clustering of samples across the three conditions, indicating transcriptomic differences. B. Heatmap depicting the gene expression profiles of Ctrl, Iso-Ctrl, and ITM2B-mut ROs, with clear differential expression patterns across conditions. C. Volcano plot and Venn diagram illustrating differentially expressed genes (TPM ≥10) in ITM2B-mut compared to Iso-Ctrl. The x-axis represents fold change (FC, log2 scale) and the y-axis indicates statistical significance (P-value, log10 scale). Genes significantly upregulated and downregulated are shown in red and blue, respectively. D. Heatmap showing similar gene expression profiles between Ctrl and Iso-Ctrl for 426 upregulated and 488 downregulated genes in ITM2B-mut ROs. Data are based on n ≥ 10 ROs from N = 3 different cell lines per condition.

### 5. Enrichment analysis of DEGs in ROs from ITM2B-mut reveals downregulation of phototransduction pathways and upregulation of cell differentiation processes

To investigate the dysregulated mechanisms underlying the ITM2B-RD phenotype, enrichment analysis of the DEGs was performed, focusing on Cellular Components (CC), Biological Processes (BP), and the Kyoto Encyclopedia of Genes and Genomes (KEGG) (Figure 5A).

**Figure 5.**
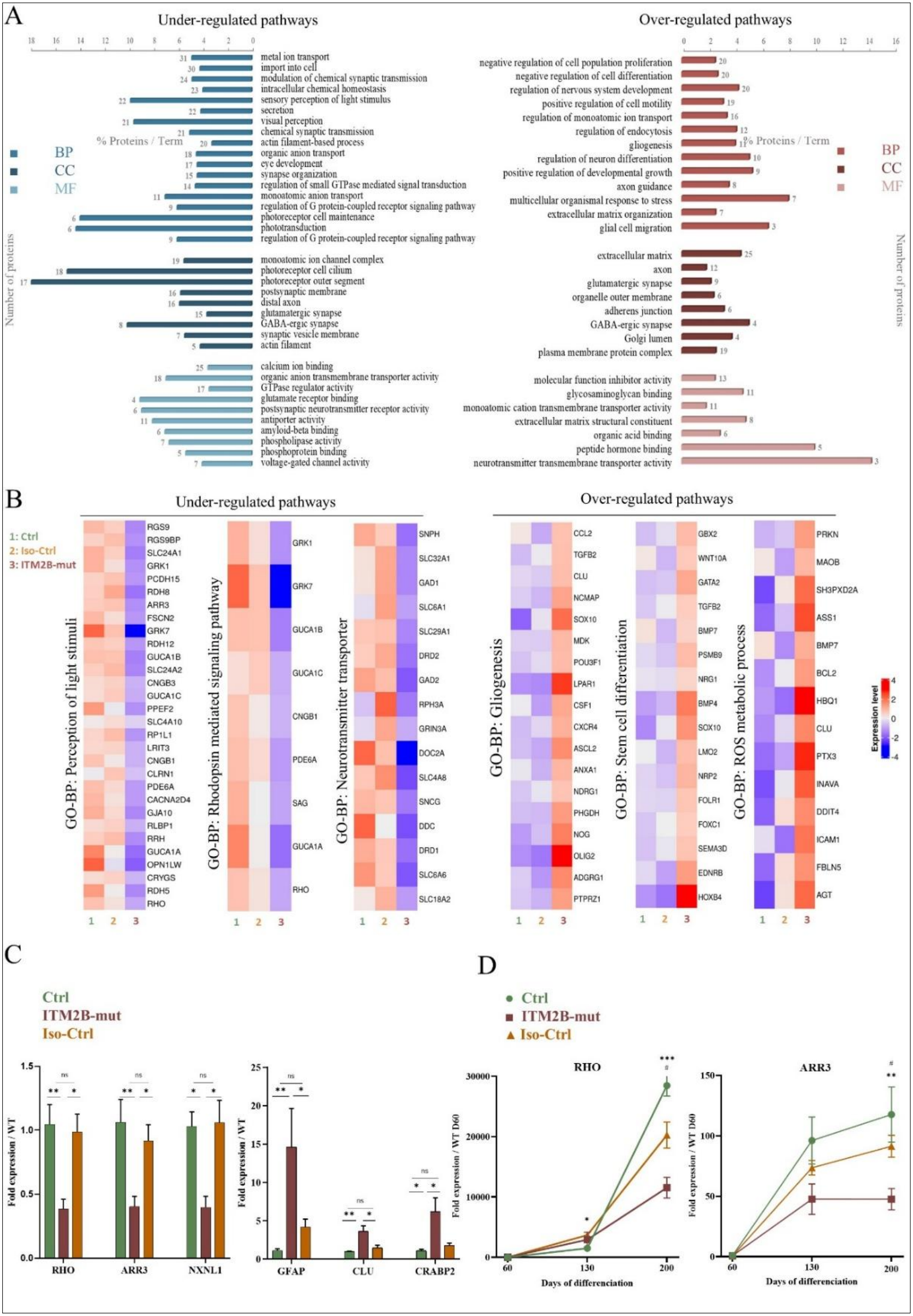
ROs from ITM2B-mut reveals downregulation of phototransduction pathways and upregulation of cell differentiation processes. A. Graphical representation of the top downregulated (blue) and upregulated (red) biological processes (BP), cellular components (CC), and molecular function (MF) pathways in ITM2B-mut ROs. B. Heatmap representation of key up- and downregulated pathways with their corresponding DEGs in ITM2B-mut ROs. C. qRT-PCR validation of *RHO*, *ARR3*, *NXNL1*, *GFAP*, *CLU*, and *CRABP2* transcriptomic differences in ITM2B-mut ROs compared to Ctrl and Iso-Ctrl ROs. Data were normalized to the geometric average ΔCt of the GAPDH housekeeping gene and expressed relative to the CTRL condition. Statistical significance was assessed using the Wilcoxon Mann-Whitney test (*P < 0.05; ***P < 0.01). Data represent mean ± SD for n ≥ 6 ROs from different passages per condition.

Gene Ontology (GO) analysis of the 488 downregulated genes revealed a significant enrichment in pathways related to phototransduction and synaptic transmission. Among these were genes encoding G protein-coupled receptor family members, including such as G protein-coupled receptor kinase 1 (*GRK1*), important for phototransduction process (Figure 5B). Additionally, genes associated with retinoic acid metabolism, particularly within the Retinol dehydrogenase family, were downregulated, likely correlated with rod PR lack of maturity. The CC analysis highlighted that the downregulated genes were predominantly enriched in components of GABAergic and glutamatergic synapses and of PRs OS, in line with the photoreceptor alterations observed in ITM2B-mut ROs.

In addition, the BP analysis of the upregulated genes revealed a strong association with cellular processes related to proliferation, differentiation, extracellular matrix organization, stress response, and reactive oxygen species metabolism. Gliogenesis was also predominantly enriched, suggesting an increase in glial cell differentiation in ITM2B-mut compared to Iso-Ctl ROs.

Expression changes in ITM2B-mut ROs from the RNA sequencing data, were confirmed for three downregulated genes (*RHO*, *ARR3*, and *NXNL1*) and three upregulated genes (*GFAP*, *CLU*, and *CRABP2*) using quantitative RT-PCR (Figure 5C). Together, these observations highlight a generalized retinal alteration with both PR impairment, at the phototransduction and synaptic level, and glial cell proliferation and activation.

Since pathway linked to reactive oxygen species was upregulated in ITM2B-mut condition and since previous studies revealed that ITM2B interacts with proteins involved in mitochondrial homeostasis and oxidative phosphorylation (Wohlschlegel *et al*., 2021; Ben Yacoub *et al*., 2026), we aimed to observe potential mitochondrial differences among the three different type of RO. Immunostaining for TOMM20, a key mitochondrial protein, revealed a significantly lower signal in ITM2B-mut ROs compared to the Ctrl and Iso-Ctrl (Figure 6A). In Ctrl and Iso-Ctrl ROs, TOMM20 was predominantly localized in the PR cell bodies and the outer synaptic layer indicating a robust mitochondrial presence in these regions. The reduced TOMM20 signal in ITM2B-mut ROs suggests a lower mitochondrial density, likely associated with a decreased number of rods and/or impaired mitochondrial biogenesis.

**Figure 6:**
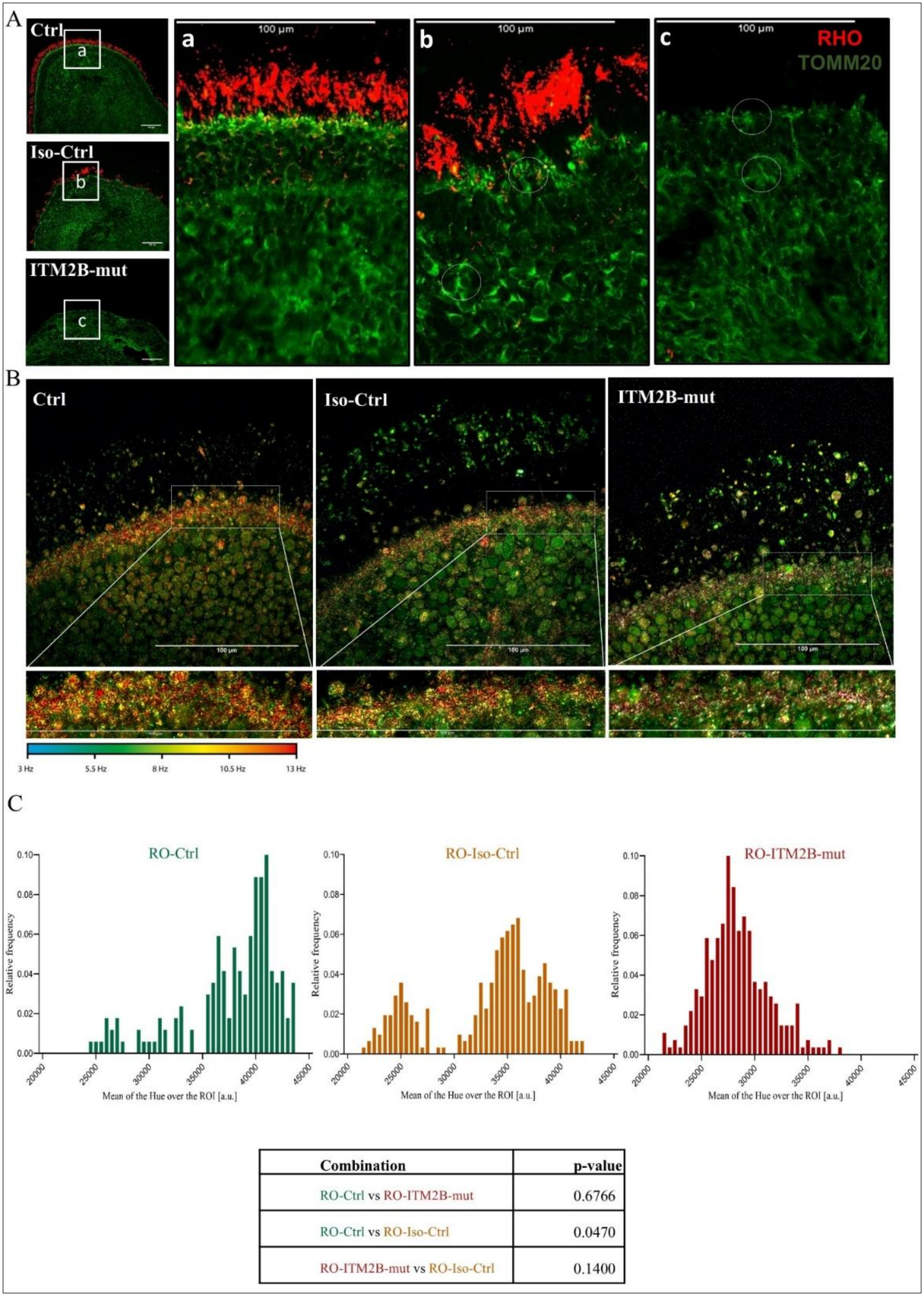
ITM2B-mut retinal organoids display a lower TOMM20 signal and a reduced D-FFOCT metabolic signal. A. Immunofluorescence analysis of TOMM20 and RHO proteins in sections of ROs, highlighting the high concentration of mitochondria in PRs and the OPL (indicated by circles). B. D-FFOCT mosaic imaging of ROs at Day 200, acquired at a single field of view of 200 x 200 µm² (3z positions selected between in the outer layers including PRs), with a resolution of 1440 x 1440 pixels. Hue scales represent mean frequency ranging from 3 to 13 Hz. C. Distribution plot showing the mean intensity of the regions of interest (ROI) selected in each condition. Higher values of Hue represent higher metabolic activity. P-values, were evaluated using the two-sample Kolmogorov-Smirnov test for each combination of distributions (RO-Ctrl vs RO-ITM2B-mut, RO-Ctrl vs RO-Iso-Ctrl, and RO-ITM2B-mut vs RO-Iso-Ctrl), are provided in the table. Significant similarity = p value ≤ 0.05. Scale bars: 100 µm.

To visualize and quantify live metabolic activity, D-FFOCT imaging was used with a color-coded intensity directly related to cellular metabolic activity levels across RO stacks, a technique described in Apelian *et al*., 2016. The RO external layer containing PR consistently displayed the highest metabolic activity across all conditions. Live imaging revealed a lower density and intensity of metabolic activity in ITM2B-mut ROs compared to both Ctrl and Iso-Ctrl ROs, indicated by the colder colors (Figure 6B). To quantify these findings, regions of interest (ROI) were manually selected across different regions and stacks of ROs. The mean intensity was calculated for each selected ROI. The distribution plot of these mean intensities indicated that ITM2B-mut ROs mitochondria had a decreased activity compared to Ctrl and Iso-Ctrl ROs although the latter exhibiting a greater variability (Figure 6C). This observation highlights a possible alteration of metabolic activity in ITM2B-mut ROs and may suggest metabolic stress, possibly as a result response to retinal cellular dysfunctions.

## DISCUSSSION

ITM2B-related Retinal Dystrophy (ITM2B-RD) is a rare inherited retinal disease, typically presenting in the third decade of life. It features RGCs degeneration, inner retinal dysfunction with late additional photoreceptor degeneration and hyperreflectivity of inner retinal layers on OCT. Given the atypical clinical presentation and limited understanding of ITM2B function in the retina, we aimed to model ITM2B-RD using ROs derived from patient iPSCs carrying ITM2B variant, as well as from an unaffected sibling and a CRISPR-Cas9-edited isogenic control. This approach allowed us to investigate the structural and functional disruptions caused by the ITM2B-RD variant.

Immunohistochemical analysis showed significant structural disorganization in both outer and inner retinal layers in the ITM2B ROs, with a notable loss of OPL structure compared to Ctrl and Iso-Ctrl. This disarray likely impairs synaptic connections between PRs and BCs and may explain the electronegative ERG observed in ITM2B-RD subjects, indicative of post-phototransduction dysfunction (Audo *et al*., 2008) potentially at the PR/BC synapses. These findings are supported by transcriptomic analyses demonstrating downregulation of several synaptic genes, including *CACNA2D4*, variants of which have been previously linked to ribbon synapse abnormalities and rod degeneration in a mouse model (Wycisk *et al*., 2006). A synaptic involvement is also supported by our proteomic analysis of the BRI23 interactome in the human retina, in which synaptic transmission was among the main processes represented and the BRI23-RD variant showed an increased abundance of synaptic molecules among its interacting proteins (Ben Yacoub *et al*., 2026). Additionally, as MGCs play a crucial role in retinal metabolism and are significantly involved in glutamate recycling and supplying neurotransmitter elements to the ribbon synapse, the impairment of this cell type could also contribute to the disorganization of the OPL observed in ITM2B-mut ROs (Bringmann *et al*., 2013).

The ROs carrying *ITM2B* variant exhibited reduced expression of genes essential for photoreceptor function, including *RHO*, *GRK7*, and *GUCA1B*, implying phototransduction defect. Strikingly, rhodopsin staining was absent in ITM2B-mut ROs, while NRL levels, marking rod precursors in early differentiation, remained unchanged between conditions, suggesting that *ITM2B* variant likely induces impaired maturation of OS structure rather than degeneration of rods. The absence of changes in the Caspase-3-dependent apoptotic pathways between the three conditions also supports this hypothesis. Furthermore, reduced IS/OS and PR length in ITM2B-mut ROs relative to isogenic control further supports PR maturation defect as well as the altered cones morphology, a finding that aligns with the cone functional abnormalities observed in ITM2B-RD patients. Nevertheless, the retinal cellular degeneration observed in patients might not be recapitulated *in vitro* in RO models, as it is likely to manifest only at advanced stages of maturation, at which point long-term organoid maintenance becomes challenging. Notably, ITM2B-mut ROs exhibit pronounced alterations in rod PRs which are less apparent in ITM2B-RD patients carrying the same variant, who only show a gradual decrease in dark-adapted a-wave amplitude overtime (Nassisi *et al*., 2021), consistent with a progressive rod degeneration after normal PR development. This observation illustrates the limitation of existing RO models for investigating PR pathologies, as they do not fully recapitulate the human retina in its native supportive environment, lacking RPE, vasculature and RGC axon connections to the brain, which may exacerbate pathogenic mechanisms.

Transcriptomic analysis indicated an upregulation of pathways related to retinal progenitor cell differentiation, gliogenesis, alongside with the upregulation of MGC markers in the ITM2B-mut ROs. Additionally, GFAP, a marker of retinal gliosis, was highly upregulated in ITM2B-mut organoids, indicating an activation of MGCs. This increased MGC reactivity is a hallmark of retinal degeneration and could reflect the attempt of MGCs to counteract retinal cell damage and degeneration (Graca, Hippert et Pearson, 2018). In addition, the hyperreflectivity seen in inner retinal layers in ITM2B-RD patient OCT scans (Audo *et al*., 2014; Nassisi *et al*., 2021) could correspond to gliosis involving MGCs secondary to retinal remodeling such as seen in macular degeneration (Bringmann *et al*., 2022). Despite these transcriptomic indications of increased gliogenesis, we did not observe any differences in vimentin immunostaining between conditions in organoid sections. This discrepancy may reflect the earlier responsiveness of RNA-level alterations compared with the temporal dynamics of protein-level detection by immunostaining. Further investigation will be necessary to elucidate this discrepancy in greater depth. While several genes from the retinol dehydrogenase family, such as *RDH8* and *RDH12*, were downregulated, *CRABP2* and *RXRG*, both key to the retinoic acid cycle, were significantly upregulated in ROs carrying ITM2B variant. The decrease in *RDH* gene expression suggests disrupted retinoic acid homeostasis, potentially contributing to PR and MGC dysfunction. The down regulation of the retinoic acid receptor Hair Less Lysine Demethylase And Nuclear Receptor Corepressor (HR) further points to a broader deregulation of retinoic acid homeostasis in ITM2B-mut ROs. The upregulation of *RXRG* and *CRABP2* may represent a compensatory mechanism to the downregulation of other PR-specific pathways, a phenomenon previously associated with PR preservation in retinal degenerative animal models (Volonté *et al*., 2021). Nevertheless, since organoids are maintained *in vitro* under culture conditions lacking RPE, which differs from the native retinal environment, these factors may influence the regulation of the pathways independently of the pathological process.

Our previous proteomic studies suggested that ITM2B and its C-terminal peptide BRI23 contribute to mitochondrial function in the human retina: mitochondrial homeostasis was among the biological processes enriched in ITM2B partners (Wohlschlegel *et al*., 2021), and the BRI23-RD variant showed an increased abundance of mitochondrial proteins among its interacting partners compared with the wild-type peptide (Ben Yacoub *et al*., 2026). Transcriptomic profiling of ITM2B-mut ROs revealed upregulation of reactive oxygen species-associated pathways, notably *PRKN*, which mediates mitochondrial quality control, and the pro-apoptotic gene *BCL-2,* which regulates cell survival. The mitochondrial alteration associated with the ITM2B-RD variant is further supported by the reduced TOMM20 staining observed in ITM2B-mut ROs compared to Ctrl and Iso-Ctrl conditions. Further evidence came from D-FFOCT imaging showing a decreased mitochondrial activity in ITM2B-mut ROs. Together with the previous findings, the ITM2B-RD variant may impair mitochondrial homeostasis in retinal cells. which suggest that ITM2B contributes to the balance of mitochondrial function in the retina. The ITM2B-RD variant, in patients, could compromise ITM2B’s function, leading to mitochondrial dysfunction, subsequently inducing cellular stress, and eventually cell death. A second hypothesis is that retinal degeneration in ITM2B-RD patients creates a metabolic stressful environment, forcing retinal cells to increase energy demands to compensate for cellular loss and sustain homeostasis. As a result, mitochondria may become dysfunctional and unable to fulfill their physiological role within the cell. Additional investigations of metabolic activity in ROs will be necessary to confirm these hypotheses. Specifically, exploring the interactions among mitochondrial function, ITM2B protein behavior, and reactive oxygen species pathways could shed light on the mechanisms by which ITM2B-RD induces cellular stress and metabolic adaptation, ultimately contributing to retinal degeneration. Such insights could pave the way for the development of therapeutic strategies targeting mitochondrial stabilization and management of reactive oxygen species metabolism in ITM2B-RD and similar retinal dystrophies.

## CONCLUSION

Overall, this study highlights the utility of patient-derived ROs in modeling ITM2B-related retinal dystrophy. ITM2B mutant ROs exhibit significant structural disorganization, notably within the OPL, aligning with clinical evidence of inner retinal dysfunction in patients. Transcriptomic profiling highlights a multifaceted disruption of gene expression: PR-related genes are markedly downregulated, whereas compensatory pathways - such as retinoic acid signaling and MGC differentiation - are upregulated, potentially representing an adaptive response to photoreceptor perturbations. The findings also suggest that ITM2B variants disrupt mitochondrial homeostasis, contributing to cellular stress and dysfunction.

Overall, this study underscores the critical role of ITM2B in retinal cell development and maturation and highlights the values of ROs as a model for investigating retinal degenerative diseases. Future research should focus on further elucidate the metabolic activity and compensatory mechanisms in these ROs, which may provide deeper understanding and therapeutic avenues for ITM2B-RD and similar retinal dystrophies.

## MATERIAL AND METHODS

### iPSC culture and organoids

Human dermal fibroblasts from a healthy 49-year-old Caucasian male and an ITM2B-RD patient were obtained via a skin biopsy at the Quinze-Vingts Hospital (Approval by French regulatory agencies: CPP Ile de France V (2012-A01333-40; P12-02) and the ANSM (B121362-32)). iPSC derived from these fibroblasts were maintained at 37°C in a 5% CO_2_/95% air incubator, with media changes every other day using mTeSR™Plus medium (Stemcell Technologies, 100-0276, Grenoble, France). Each week, the cells were passaged in vitronectin-coated 60 mm petri dishes using Gentle Cell Dissociation Reagent (Stemcell Technologies, 100-0485). The differentiation of iPSCs into ROs was carried out following the protocol by (Reichman *et al*., 2017; Slembrouck-Brec *et al*., 2019; Rodrigues *et al*., 2022). Once cells reached 70-80% confluence, they were transitioned to chemically defined Essential 6 medium (Stemcell, 05946). Two days later, the medium was replaced with E6N2 medium, comprising Essential 6 medium and N2 supplement (Thermo Fisher Scientific, 07152). After 28 days, self-formed ROs were identified, isolated using a needle, and transferred to 6-well plates containing ProB27 medium with 10 ng/ml animal-free recombinant human FGF2 (PeproTech, 100-18B, Neuilly sur Seine, France) for one week. For the development of pseudo-laminated organoids, at 80 days of maturation, structures were transferred to 24-well plates with ProB27 medium supplemented with 2% B27 without vitamin A (Thermo Fisher Scientific, 12587010). Organoids were imaged with the CKX53 inverted Microscope (Olympus ™) and the outer segments were measured using CellSense Olympus software.

### Cryosections, Immunostaining and cell counting

ROs were harvested at various maturation time points. ROs were fixed in 4% paraformaldehyde (PFA) for 15 minutes and washed twice with PBS before incubation overnight at 4°C in Phosphate Buffered Saline (PBS) containing 30% sucrose. The structures were then embedded in a solution of PBS with 7.5% gelatin and 10% sucrose, and followed by freezing in isopentane at −80°C. Ten-micrometer-thick histological sections were prepared using a cryostat and collected for immunostaining. Non-specific binding sites were blocked for 1 hour at room temperature using a blocking buffer composed of PBS (1X), 0.2% gelatin, and 0.25% Triton X-100. Slides were then incubated overnight at 4°C with the primary antibody (Table 1) diluted in the blocking buffer. Sections were washed three times with a washing solution containing PBS (1X) and 0.1% Tween 20. Subsequently, slides were incubated for 1 hour at room temperature with secondary antibodies conjugated with either Alexa Fluor 488 or Cy3, diluted 1:1000, along with 1:1000 diluted diamidino-2-phenylindole (DAPI) to counterstain the nuclei. Image acquisition and image analysis were performed at the Vision Institute HTS Facility. Fluorescent signals were captured using a Confocal Quantification 1 (CQ1) CellVoyager™ confocal microscope (Yokogawa). Cell counting was performed using the CellPathFinder software, the High Content Analysis software associated with the CQ1 microscope. Multiple regions of interest (ROIs) were manually selected in each RO sections before automatic counting. Data were analyzed using the Mann-Whitney U test, a non-parametric test, with PRISM GraphPad™ software.

**Table 1.** Antibody and Probes references.

| **Primary Antibodies** | **Species** | **Dilution** | **Reference** |
|---|---|---|---|
| ***ARR3*** | *Goat* | *1:500* | Novus - NBP1-37003 |
| ***AP-2*** | *Mouse* | *1:100* | DSHB- 5E4 |
| ***BRI23*** | *Rabbit* | *1:250* | Gift Pr. Oliver Wirth (Universitäts medizin Göttingen Georg Augut universität) |
| ***Cleaved CASPASE-3*** | *Rabbit* | *1:400* | Cell signaling - 9661S |
| ***CRX*** | *Mouse* | *1:5000* | Abnova-H00001406-M02 |
| ***ITM2B*** | *Rabbit* | 1:100 | Thermo Fisher Scientific- PA531441 |
| ***LHX1*** | *Mouse* | *1:20* | DSHB- |
| ***NRL*** | *Goat* | *1:100* | Biotechne- AF2945 |
| ***PAX6*** | *Rabbit* | *1:500* | Thermo Fisher Scientific - 426600 |
| ***PKCα*** | *Rabbit* | 1 :200 | Abcam - ab32376 |
| ***RHO*** | *Mouse* | *1:500* | Merck- MABN15 |
| ***RBPMS*** | *Rabbit* | *1:600* | Phosphosolution -1830 |
| ***RIBEYE*** | *Rabbit* | *1:800* | SYNSY- 192-103 |
| ***TOMM20*** | *Rabbit* | *1:200* | Thermo Fisher Scientific - PA5 52843 |
| ***VIMENTIN*** | *Goat* | *1:1000* | Santa Cruz Biotechnology- sc-7557 |
| ***VSX2*** | *Mouse* | 1:500 | Santa Cruz - sc-365519 |
| **Secondary Antibodies** |  |  |  |
| ***Anti-mouse 488 IgG*** | *Donkey* | *1:1000* | Jackson ImmunoResearch- 715-545-150 |
| ***Anti-mouse Cy3 IgG*** | *Donkey* | *1:1000* | Jackson ImmunoResearch - 715-165-150 |
| ***Anti-goat 488 IgG*** | *Donkey* | *1:1000* | Jackson ImmunoResearch - 705-545-147 |
| ***Anti-rabbit Cy3 IgG*** | *Donkey* | *1:1000* | Jackson ImmunoResearch -711-165-152 |
| ***Anti-rabbit 488 IgG*** | *Donkey* | *1:1000* | Jackson ImmunoResearch -711-545-152 |
| ***Anti-mouse HRP*** | *Donkey* | *1:10 000* | Jackson ImmunoResearch - 715-035-150 |
| ***Anti-rabbit HRP*** | *Donkey* | *1: 10 000* | Jackson ImmunoResearch - 111-035-003 |
| **RT-qPCR probes** |  |  | **Reference** |
| ***ARR3*** |  |  | Hs00182888_m1 |
| ***CLU*** |  |  | Hs00156548_m1 |
| ***CRABP2*** |  |  | Hs00275636_m1 |
| ***GFAP*** |  |  | Hs00909233_m1 |
| ***NXNL1*** |  |  | Hs00370782_m1 |
| ***RHO*** |  |  | Hs00892431_m1 |

### RNA extraction

Total RNA from ROs was extracted at 200 days of maturation. For each condition, four independent samples (n=4) containing at least 10 ROs per samples were used. RNA extraction was performed using R-Neasy Mini kit (Qiagen, Hilden, 74106, Germany) according to the manufacturer’s instructions. The quality of extracted RNAs was then validated using the Agilent RNA 6000 Nano kit on a Bioanalyzer 2100 (Agilent Technology, 5067-1511, Courtabœuf, France).

### Bulk RNA-sequencing

Bulk RNA sequencing was performed by Integragen ™ platform. Library preparation followed the NEBNext Ultra II Directional RNA Library Prep Kit for Illumina in accordance with supplier recommendations.

Key steps in this protocol included purifying PolyA-containing mRNA molecules from 100ng total RNA using poly-T oligo attached magnetic beads (NEB magnetic mRNA Isolation Kit, New England Biolabs, Evry, France). This was followed by fragmentation with divalent cations at an elevated temperature to obtain approximately 300bp fragments, double strand cDNA synthesis, Illumina adapter ligation, and cDNA library amplification by PCR for sequencing. Sequencing was conducted using paired end 100 bp reads on the Illumina Novaseq-X platform. Image analysis and base calling were performed using Illumina Real Time Analysis (3.4.4) with default settings.

### Quantification of gene expression

STAR was used to determine the number of reads associated with each gene in the Gencode v31 annotation focusing on protein-coding genes, antisense and lincRNAs. Raw counts for each sample were imported into R statistical software. The extracted count matrix was normalized for library size and gene coding length to compute TPM (transcript per million) expression levels.

### Unsupervised analysis

The Bioconductor edgeR package was used to import raw counts into R statistical software, and calculate normalized log2 CPM (counts per millions of mapped reads) using the TMM (weighted trimmed mean of M-values) normalization procedure. The normalized expression matrix for the 1000 most variable genes (based on standard deviation) was then used to classify samples according to their gene expression patterns through principal component analysis (PCA), hierarchical clustering and consensus clustering. PCA was performed by FactoMineR::PCA function with the parameters “ncp = 10, scale.unit = FALSE”. Hierarchical clustering was performed by stats::hclust function with Euclidean distance and the ward.D method. Consensus clustering was performed using ConsensusClusterPlus::ConsensusClusterPlus function to assess cluster stability. We established consensus partitions of the dataset into K clusters (for K = 2, 3 and 8), based on 1,000 resampling iterations (80% of genes, 80% of sample) of hierarchical clustering, with Euclidean distance and the ward.D method. The cumulative distribution functions (CDFs) of the consensus matrices were analyzed to determine the optimal number of clusters (e.g., K = 3), considering both the shape of the functions and the area under the CDF curves. t-SNE analysis was performed using the Bioconductor Rtsne package applied to the PCA object (theta=0.0, max_iter=1000). (theta=0.0, perplexity=, max_iter=1000)

### Differential expression analysis

The Bioconductor edgeR package was again used to import raw counts into R statistical software. Differential expression analysis was conducted using the Bioconductor limma package and the voom transformation. To enhance the statistical power of the analysis, only genes expressed in at least one sample (TPM ≥ 10) were considered. A p-value threshold of ≤ 0.05 and a minimum fold change of 2 were used to define differentially expressed genes.

### RTqPCR validation

cDNA was synthesized from 100 ng of total RNA with QuantiTect reverse transcription kit (Qiagen, 205311, Courtabœuf) and were then diluted at a 1/20 ratio in DNase-free water. Quantitative PCR (qPCR) analysis was performed on the QuantStudio ™ 6 pro Real Time PCR System using a custom TaqMan Array on 96-well fast plates with TaqMan Gene expression Master Mix (Thermo Fisher Scientific, 4444556), following the manufacturer’s instructions. All primers and MGB (Minor Groove Binder) probes labeled with FAM for amplification were purchased from Life Technologies (Table 1). Results were normalized against the *GAPDH* housekeeping gene. All experiments were conducted with a minimum of three independent biological replicates and DeltaCt method was used to quantify gene expression. qPCR results are expressed as the mean ± S.E.M. with statistical significance (p value ≤ 0.05) determined using a non-parametric Kruskal-Wallis test in Prism 7 (GraphPad software).

### Dynamic full-field optical coherence tomography (D-FFOCT)

D-FFOCT was performed on ROs as described by (Monfort *et al*., 2023). ROs matured to approximately Day 200 were transferred into a black, flat-bottomed glass 24-well plate suitable for microscopy (ibidi GmbH, Gräfelfing, Germany), and the well was filled with freshly warmed culture medium. Three organoids per condition (n=3) were used for imaging. A total of 1024 frames were acquired to generate the colored images field calculate the metrics, with an exposure time of 2.4 ms per image and a frequency of 400 Hz. To maintain high-resolution imaging over the images field a mosaic approach was employed, capturing multiple tiles for each plane (200×200 µm² field of view) and subsequently stitching them together during post-processing. A single ROI was selected per organoid, capturing frames at depths of 100 µm, 125 µm, and 150 µm. The color scale was recalculated for each image, with normalization of the Hue channel across images from the same experiment to enable quantitative comparison. Given that three organoids were analyzed per condition, this resulted in a total of 27 images per condition, which were analyzed and compared during post-processing. ROIs corresponding to mitochondria were manually selected and analyzed for intensity levels.

## DECLARATIONS

### Ethics approval and consent to participate

Human dermal fibroblasts from a healthy 49-year-old Caucasian male and an IRRD patient were obtained via a skin biopsy at the Quinze-Vingts Hospital. This study was conducted in accordance with the ethical principles of the Declaration of Helsinki and was approved by the French regulatory agency ‘Agence Nationale de Sécurité du Médicament et des Produits de Santé (ANSM) (B121362-32) and the Ethic comité (Comité de Protection de Personnes (CPP) Ile de France V (2012-A01333-40; P12-02). Written informed consent was obtained from all subjects for the skin biopsy and the publication of subsequent scientific fundings.

### Consent for publication

Not applicable

### Availability of data and materials

The RNA-sequencing data discussed in this publication have been deposited in NCBI’s Gene Expression Omnibus (Edgar *et al*., 2002) and are accessible through GEO Series accession number GSE358625 (https://www.ncbi.nlm.nih.gov/geo/query/acc.cgi?acc=GSE358625).

### Authors’ contributions

**TBY**: Resources, Conceptualization, Investigation, Methodology, Validation, Visualization and Writing. **JW**: Resources, Conceptualization, Investigation **CL**: Resources, Investigation, Methodology and Validation **VD**: Resources **SZ**: Resources, Investigation and Methodology **PF**: Resources, Investigation and Methodology **AA**: Resources, Investigation **JN**: Formal analysis **AP**: Resources and Methodology **SA**: Investigation **TM**: Resources and Methodology **KG**: Resources **OG**: Resources and critical review **CZ**: Supervision, Funding acquisition, **IA**: Conceptualization, Project administration, Supervision, Writing and Funding acquisition.

---

**Supplementary data 1:**
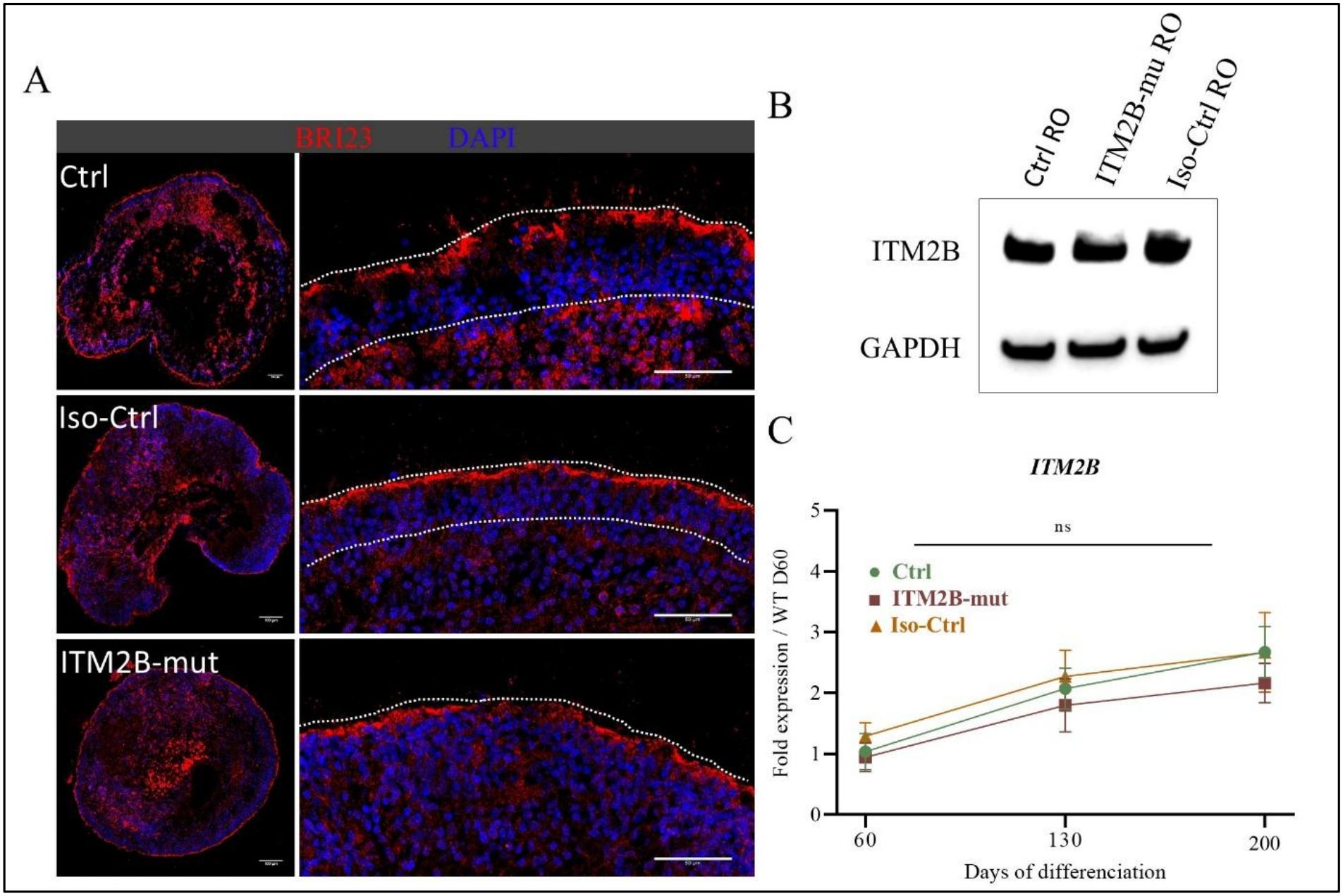
The ITM2B-RD variant does not affect ITM2B expression or BRI23 localization. **A.** Immunostaining of BRI23 in Ctrl, Iso-Ctrl, and ITM2B-mut ROs sections at day 200, with nuclei counterstained using DAPI (blue). **B.** Western blot analysis of ITM2B protein levels in Ctrl, Iso-Ctrl, and ITM2B-mut ROs lysates, alongside human retinal protein lysate as a control at D200. **C.** Time-course graph depicting ITM2B fold-expression in Ctrl, Iso-Ctrl, and ITM2B-mut ROs from day 60 to day 200, measured by qRT-PCR. Data were normalized against the geometric average ΔCt of the GAPDH housekeeping gene. Statistical significance was assessed using the Kruskal–Wallis test (p value ≤ 0.05) for n ≥ 20 organoids per condition. Scale bars: 100 µm and 50 µm.

**Supplementary data 2:**
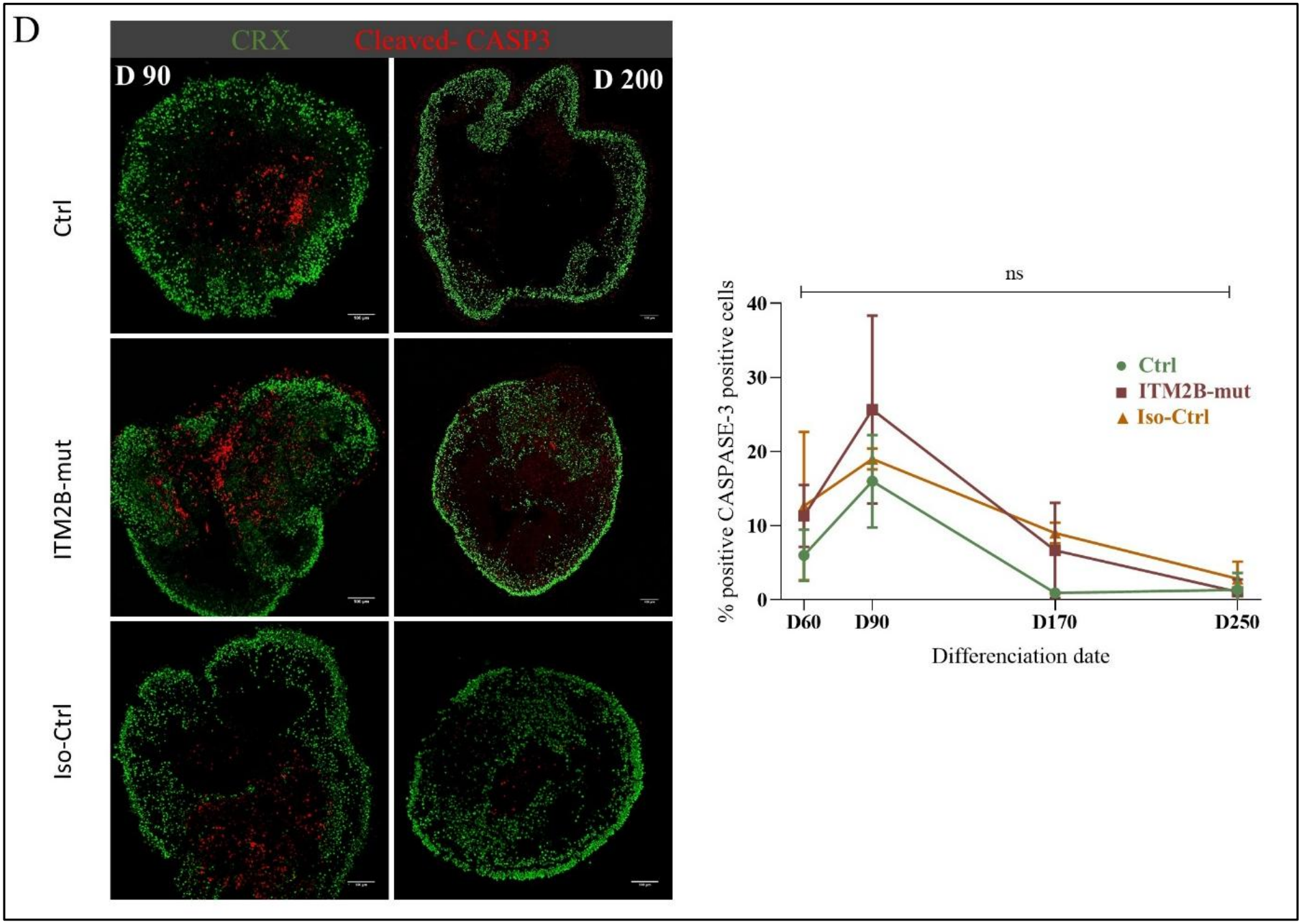
The RD variant does not induce changes in cell apoptosis. **D.** Immunostaining of CRX and Cleaved Caspase-3 in Ctrl, Iso-Ctrl, and ITM2B-mut ROs at day 90 and day 250, showing no significant increase in apoptosis. Quantitative analysis of Cleaved Caspase-3 staining from day 60 to day 250 in Ctrl, Iso-Ctrl, and ITM2B-mut ROs. Data represent mean ± SEM for n = 3 RO clones per condition. Scale bars: 100 µm.

**Supplementary data 3:** List of the 426 upregulated genes in ITM2B-mut ROs vs Iso-Ctrl ROs.

| **Gene Name** | **Description** |
|---|---|
| *ABCC9* | ATP binding cassette subfamily C member 9 |
| *ABTB2* | ankyrin repeat and BTB domain containing 2 |
| *AC006059.2* | novel protein |
| *AC080038.1* | mannose receptor C type 2 |
| *AC087289.1* | tripartite motif containing 47 |
| *ACKR1* | atypical chemokine receptor 1 (Duffy blood group) |
| *ACTA2* | actin alpha 2, smooth muscle |
| *ADAMTS19* | ADAM metallopeptidase with thrombospondin type 1 motif 19 |
| *ADAMTSL1* | ADAMTS like 1 |
| *ADCY8* | adenylate cyclase 8 |
| *ADCYAP1R1* | ADCYAP receptor type I |
| *ADGRB3* | adhesion G protein-coupled receptor B3 |
| *ADGRG1* | adhesion G protein-coupled receptor G1 |
| *ADM2* | adrenomedullin 2 |
| *AGT* | Angiotensinogen |
| *AHNAK* | AHNAK nucleoprotein |
| *AIM2* | absent in melanoma 2 |
| *ALCAM* | activated leukocyte cell adhesion molecule |
| *ALPL* | alkaline phosphatase, biomineralization associated |
| *AMOT* | Angiomotin |
| *ANGPT1* | angiopoietin 1 |
| *ANKFN1* | ankyrin repeat and fibronectin type III domain containing 1 |
| *ANOS1* | anosmin 1 |
| *ANXA1* | annexin A1 |
| *ARHGAP20* | Rho GTPase activating protein 20 |
| *ARHGEF6* | Rac/Cdc42 guanine nucleotide exchange factor 6 |
| *ASCL2* | achaete-scute family bHLH transcription factor 2 |
| *ASPM* | abnormal spindle microtubule assembly |
| *ASS1* | argininosuccinate synthase 1 |
| *ATP6V1C2* | ATPase H+ transporting V1 subunit C2 |
| *B2M* | beta-2-microglobulin |
| *B4GALNT3* | beta-1,4-N-acetyl-galactosaminyltransferase 3 |
| *BAIAP2L1* | BAI1 associated protein 2 like 1 |
| *BBOX1* | gamma-butyrobetaine hydroxylase 1 |
| *BCL2* | BCL2 apoptosis regulator |
| *BHLHE40* | basic helix-loop-helix family member e40 |
| *BIRC5* | baculoviral IAP repeat containing 5 |
| *BLACAT1* | bladder cancer associated transcript 1 |
| *BMP4* | bone morphogenetic protein 4 |
| *BMP7* | bone morphogenetic protein 7 |
| *BMPR1B* | bone morphogenetic protein receptor type 1B |
| *BRINP2* | BMP/retinoic acid inducible neural specific 2 |
| *BRINP3* | BMP/retinoic acid inducible neural specific 3 |
| *BVES* | blood vessel epicardial substance |
| *C11orf96* | chromosome 11 open reading frame 96 |
| *C21orf62* | chromosome 21 open reading frame 62 |
| *C2orf72* | chromosome 2 open reading frame 72 |
| *C3orf70* | chromosome 3 open reading frame 70 |
| *C4A* | complement C4A (Rodgers blood group) |
| *C4B* | complement C4B (Chido blood group) |
| *C5orf38* | chromosome 5 open reading frame 38 |
| *C5orf49* | chromosome 5 open reading frame 49 |
| *CABP7* | calcium binding protein 7 |
| *CACNA2D3* | calcium voltage-gated channel auxiliary subunit alpha2delta 3 |
| *CADM3* | cell adhesion molecule 3 |
| *CAMK1G* | calcium/calmodulin dependent protein kinase IG |
| *CARMIL1* | capping protein regulator and myosin 1 linker 1 |
| *CCDC136* | coiled-coil domain containing 136 |
| *CCDC141* | coiled-coil domain containing 141 |
| *CCDC172* | coiled-coil domain containing 172 |
| *CCDC60* | coiled-coil domain containing 60 |
| *CCDC88C* | coiled-coil domain containing 88C |
| *CCL2* | C-C motif chemokine ligand 2 |
| *CCNB2* | cyclin B2 |
| *CCNJL* | cyclin J like |
| *CD74* | CD74 molecule |
| *CD99* | CD99 molecule (Xg blood group) |
| *CDH1* | cadherin 1 |
| *CDH12* | cadherin 12 |
| *CDKN1C* | cyclin dependent kinase inhibitor 1C |
| *CFAP126* | cilia and flagella associated protein 126 |
| *CHRNB4* | cholinergic receptor nicotinic beta 4 subunit |
| *CHRND* | cholinergic receptor nicotinic delta subunit |
| *CHST15* | carbohydrate sulfotransferase 15 |
| *CHST9* | carbohydrate sulfotransferase 9 |
| *CLC* | Charcot-Leyden crystal galectin |
| *CLDN1* | claudin 1 |
| *CLU* | Clusterin |
| *CMBL* | carboxymethylenebutenolidase homolog |
| *CNGA1* | cyclic nucleotide gated channel alpha 1 |
| *CNN3* | calponin 3 |
| *CNTNAP4* | contactin associated protein like 4 |
| *COL3A1* | collagen type III alpha 1 chain |
| *COL4A1* | collagen type IV alpha 1 chain |
| *COL5A2* | collagen type V alpha 2 chain |
| *COX4I2* | cytochrome c oxidase subunit 4I2 |
| *CPXM2* | carboxypeptidase X, M14 family member 2 |
| *CRABP2* | cellular retinoic acid binding protein 2 |
| *CRISPLD1* | cysteine rich secretory protein LCCL domain containing 1 |
| *CRYBG1* | crystallin beta-gamma domain containing 1 |
| *CSF1* | colony stimulating factor 1 |
| *CSRP1* | cysteine and glycine rich protein 1 |
| *CTNNA3* | catenin alpha 3 |
| *CXCR4* | C-X-C motif chemokine receptor 4 |
| *CYP26A1* | cytochrome P450 family 26 subfamily A member 1 |
| *CYYR1* | cysteine and tyrosine rich 1 |
| *DAW1* | dynein assembly factor with WD repeats 1 |
| *DBI* | diazepam binding inhibitor, acyl-CoA binding protein |
| *DCT* | dopachrome tautomerase |
| *DDIT4* | DNA damage inducible transcript 4 |
| *DENND1C* | DENN domain containing 1C |
| *DGKB* | diacylglycerol kinase beta |
| *DGKG* | diacylglycerol kinase gamma |
| *DIRAS3* | DIRAS family GTPase 3 |
| *DKKL1* | dickkopf like acrosomal protein 1 |
| *DLK1* | delta like non-canonical Notch ligand 1 |
| *DLL3* | delta like canonical Notch ligand 3 |
| *DMBX1* | diencephalon/mesencephalon homeobox 1 |
| *DMRT3* | doublesex and mab-3 related transcription factor 3 |
| *DRAM1* | DNA damage regulated autophagy modulator 1 |
| *DUSP9* | dual specificity phosphatase 9 |
| *DYRK3* | dual specificity tyrosine phosphorylation regulated kinase 3 |
| *EBF3* | EBF transcription factor 3 |
| *EDNRB* | endothelin receptor type B |
| *EFHD1* | EF-hand domain family member D1 |
| *EIF3E* | eukaryotic translation initiation factor 3 subunit E |
| *ELOVL3* | ELOVL fatty acid elongase 3 |
| *EMILIN1* | elastin microfibril interfacer 1 |
| *EMILIN2* | elastin microfibril interfacer 2 |
| *EMILIN3* | elastin microfibril interfacer 3 |
| *EMP1* | epithelial membrane protein 1 |
| *ENO4* | enolase 4 |
| *ERAP2* | endoplasmic reticulum aminopeptidase 2 |
| *ETS2* | ETS proto-oncogene 2, transcription factor |
| *EYA2* | EYA transcriptional coactivator and phosphatase 2 |
| *F2R* | coagulation factor II thrombin receptor |
| *F5* | coagulation factor V |
| *FAM114A1* | family with sequence similarity 114 member A1 |
| *FAM181A* | family with sequence similarity 181 member A |
| *FAM189A2* | family with sequence similarity 189 member A2 |
| *FAM43A* | family with sequence similarity 43 member A |
| *FAM83D* | family with sequence similarity 83 member D |
| *FAS* | Fas cell surface death receptor |
| *FBLN5* | fibulin 5 |
| *FGF1* | fibroblast growth factor 1 |
| *FGF8* | fibroblast growth factor 8 |
| *FGFBP3* | fibroblast growth factor binding protein 3 |
| *FGFR3* | fibroblast growth factor receptor 3 |
| *FIBIN* | fin bud initiation factor homolog |
| *FJX1* | four-jointed box kinase 1 |
| *FLNC* | filamin C |
| *FOLR1* | folate receptor 1 |
| *FOXB1* | forkhead box B1 |
| *FOXC1* | forkhead box C1 |
| *FOXJ1* | forkhead box J1 |
| *FOXO6* | forkhead box O6 |
| *FRMPD3* | FERM and PDZ domain containing 3 |
| *GABBR2* | gamma-aminobutyric acid type B receptor subunit 2 |
| *GABRQ* | gamma-aminobutyric acid type A receptor theta subunit |
| *GADD45G* | growth arrest and DNA damage inducible gamma |
| *GALNT17* | polypeptide N-acetylgalactosaminyltransferase 17 |
| *GASK1A* | golgi associated kinase 1A |
| *GATA2* | GATA binding protein 2 |
| *GBP3* | guanylate binding protein 3 |
| *GBX2* | gastrulation brain homeobox 2 |
| *GDF3* | growth differentiation factor 3 |
| *GEM* | GTP binding protein overexpressed in skeletal muscle |
| *GLI2* | GLI family zinc finger 2 |
| *GMDS* | GDP-mannose 4,6-dehydratase |
| *GNB4* | G protein subunit beta 4 |
| *GNG12* | G protein subunit gamma 12 |
| *GPC3* | glypican 3 |
| *GPC5* | glypican 5 |
| *GPC6* | glypican 6 |
| *GPT2* | glutamic--pyruvic transaminase 2 |
| *GRAMD2B* | GRAM domain containing 2B |
| *GRIK2* | glutamate ionotropic receptor kainate type subunit 2 |
| *GRIN2D* | glutamate ionotropic receptor NMDA type subunit 2D |
| *GRM6* | glutamate metabotropic receptor 6 |
| *GSDME* | gasdermin E |
| *GSG1* | germ cell associated 1 |
| *GXYLT2* | glucoside xylosyltransferase 2 |
| *GYG2* | glycogenin 2 |
| *GYPC* | glycophorin C (Gerbich blood group) |
| *HBQ1* | hemoglobin subunit theta 1 |
| *HERC5* | HECT and RLD domain containing E3 ubiquitin protein ligase 5 |
| *HEY2* | hes related family bHLH transcription factor with YRPW motif 2 |
| *HIC1* | HIC ZBTB transcriptional repressor 1 |
| *HLA-DQB2* | major histocompatibility complex, class II, DQ beta 2 |
| *HLA-DRA* | major histocompatibility complex, class II, DR alpha |
| *HNMT* | histamine N-methyltransferase |
| *HOPX* | HOP homeobox |
| *HOXB2* | homeobox B2 |
| *HOXB3* | homeobox B3 |
| *HOXB4* | homeobox B4 |
| *HOXB5* | homeobox B5 |
| *HOXB6* | homeobox B6 |
| *HOXB7* | homeobox B7 |
| *HOXB8* | homeobox B8 |
| *HOXB9* | homeobox B9 |
| *HOXC4* | homeobox C4 |
| *HOXD4* | homeobox D4 |
| *HOXD8* | homeobox D8 |
| *HRH1* | histamine receptor H1 |
| *HS3ST4* | heparan sulfate-glucosamine 3-sulfotransferase 4 |
| *HSPB1* | heat shock protein family B (small) member 1 |
| *ICAM1* | intercellular adhesion molecule 1 |
| *IFI16* | interferon gamma inducible protein 16 |
| *IFITM1* | interferon induced transmembrane protein 1 |
| *IGDCC4* | immunoglobulin superfamily DCC subclass member 4 |
| *IGF2* | insulin like growth factor 2 |
| *IGFBP5* | insulin like growth factor binding protein 5 |
| *IGFBP7* | insulin like growth factor binding protein 7 |
| *IGFBPL1* | insulin like growth factor binding protein like 1 |
| *IL17RD* | interleukin 17 receptor D |
| *INAVA* | innate immunity activator |
| *INHBE* | inhibin subunit beta E |
| *IRX1* | iroquois homeobox 1 |
| *IRX2* | iroquois homeobox 2 |
| *ISG15* | ISG15 ubiquitin like modifier |
| *ISM2* | isthmin 2 |
| *ISOC1* | isochorismatase domain containing 1 |
| *ITPKB* | inositol-trisphosphate 3-kinase B |
| *ITPRIP* | inositol 1,4,5-trisphosphate receptor interacting protein |
| *KCNA3* | potassium voltage-gated channel subfamily A member 3 |
| *KCNAB1* | potassium voltage-gated channel subfamily A member regulatory beta subunit 1 |
| *KCNF1* | potassium voltage-gated channel modifier subfamily F member 1 |
| *KCNG4* | potassium voltage-gated channel modifier subfamily G member 4 |
| *KCNJ8* | potassium voltage-gated channel subfamily J member 8 |
| *KCNK15* | potassium two pore domain channel subfamily K member 15 |
| *KCNN3* | potassium calcium-activated channel subfamily N member 3 |
| *KCNQ1* | potassium voltage-gated channel subfamily Q member 1 |
| *KCNQ3* | potassium voltage-gated channel subfamily Q member 3 |
| *KCNS2* | potassium voltage-gated channel modifier subfamily S member 2 |
| *KIF15* | kinesin family member 15 |
| *KIF19* | kinesin family member 19 |
| *KIRREL2* | kirre like nephrin family adhesion molecule 2 |
| *LAMA4* | laminin subunit alpha 4 |
| *LAYN* | Layilin |
| *LEMD1* | LEM domain containing 1 |
| *LFNG* | LFNG O-fucosylpeptide 3-beta-N-acetylglucosaminyltransferase |
| *LGALS1* | galectin 1 |
| *LGALSL* | galectin like |
| *LINGO3* | leucine rich repeat and Ig domain containing 3 |
| *LIX1* | limb and CNS expressed 1 |
| *LMO2* | LIM domain only 2 |
| *LMO3* | LIM domain only 3 |
| *LPAR1* | lysophosphatidic acid receptor 1 |
| *LPAR4* | lysophosphatidic acid receptor 4 |
| *LRATD1* | LRAT domain containing 1 |
| *LRRTM2* | leucine rich repeat transmembrane neuronal 2 |
| *LTBP1* | latent transforming growth factor beta binding protein 1 |
| *LYPD1* | LY6/PLAUR domain containing 1 |
| *MAOB* | monoamine oxidase B |
| *MBP* | myelin basic protein |
| *MCC* | MCC regulator of WNT signaling pathway |
| *MCTP1* | multiple C2 and transmembrane domain containing 1 |
| *MDFI* | MyoD family inhibitor |
| *MDK* | Midkine |
| *MELK* | maternal embryonic leucine zipper kinase |
| *MET* | MET proto-oncogene, receptor tyrosine kinase |
| *MFNG* | MFNG O-fucosylpeptide 3-beta-N-acetylglucosaminyltransferase |
| *MGST1* | microsomal glutathione S-transferase 1 |
| *MORN5* | MORN repeat containing 5 |
| *MRLN* | Myoregulin |
| *MSN* | Moesin |
| *MYCL* | MYCL proto-oncogene, bHLH transcription factor |
| *MYCN* | MYCN proto-oncogene, bHLH transcription factor |
| *MYOG* | Myogenin |
| *MYORG* | myogenesis regulating glycosidase (putative) |
| *NAALADL2* | N-acetylated alpha-linked acidic dipeptidase like 2 |
| *NCAM2* | neural cell adhesion molecule 2 |
| *NCMAP* | non-compact myelin associated protein |
| *NDRG1* | N-myc downstream regulated 1 |
| *NECAB2* | N-terminal EF-hand calcium binding protein 2 |
| *NEUROD4* | neuronal differentiation 4 |
| *NFIA* | nuclear factor I A |
| *NHLH1* | nescient helix-loop-helix 1 |
| *NIPAL1* | NIPA like domain containing 1 |
| *NKAIN4* | sodium/potassium transporting ATPase interacting 4 |
| *NOG* | Noggin |
| *NOTCH3* | notch receptor 3 |
| *NPAS3* | neuronal PAS domain protein 3 |
| *NPHS1* | NPHS1 adhesion molecule, nephrin |
| *NPY* | neuropeptide Y |
| *NRG1* | neuregulin 1 |
| *NRP2* | neuropilin 2 |
| *NTN1* | netrin 1 |
| *NTS* | Neurotensin |
| *OLIG2* | oligodendrocyte transcription factor 2 |
| *OSMR* | oncostatin M receptor |
| *PAMR1* | peptidase domain containing associated with muscle regeneration 1 |
| *PAX5* | paired box 5 |
| *PBK* | PDZ binding kinase |
| *PCP4* | Purkinje cell protein 4 |
| *PGAM2* | phosphoglycerate mutase 2 |
| *PHGDH* | phosphoglycerate dehydrogenase |
| *PIFO* | primary cilia formation |
| *PIK3R1* | phosphoinositide-3-kinase regulatory subunit 1 |
| *PIMREG* | PICALM interacting mitotic regulator |
| *PIRT* | phosphoinositide interacting regulator of transient receptor potential channels |
| *PLAAT4* | phospholipase A and acyltransferase 4 |
| *PLEKHG4B* | pleckstrin homology and RhoGEF domain containing G4B |
| *PLPP3* | phospholipid phosphatase 3 |
| *PLSCR1* | phospholipid scramblase 1 |
| *PLSCR4* | phospholipid scramblase 4 |
| *PMP22* | peripheral myelin protein 22 |
| *PNMT* | phenylethanolamine N-methyltransferase |
| *POU3F1* | POU class 3 homeobox 1 |
| *POU6F2* | POU class 6 homeobox 2 |
| *PPP1R14A* | protein phosphatase 1 regulatory inhibitor subunit 14A |
| *PPP1R17* | protein phosphatase 1 regulatory subunit 17 |
| *PPP1R3B* | protein phosphatase 1 regulatory subunit 3B |
| *PPP1R3C* | protein phosphatase 1 regulatory subunit 3C |
| *PRDM1* | PR/SET domain 1 |
| *PRELP* | proline and arginine rich end leucine rich repeat protein |
| *PRKG2* | protein kinase cGMP-dependent 2 |
| *PRKN* | parkin RBR E3 ubiquitin protein ligase |
| *PRL* | Prolactin |
| *PRODH* | proline dehydrogenase 1 |
| *PROSER2* | proline and serine rich 2 |
| *PRR11* | proline rich 11 |
| *PRR18* | proline rich 18 |
| *PRSS12* | serine protease 12 |
| *PRSS56* | serine protease 56 |
| *PRUNE2* | prune homolog 2 with BCH domain |
| *PSAT1* | phosphoserine aminotransferase 1 |
| *PSMB9* | proteasome subunit beta 9 |
| *PTPN14* | protein tyrosine phosphatase non-receptor type 14 |
| *PTPRE* | protein tyrosine phosphatase receptor type E |
| *PTPRZ1* | protein tyrosine phosphatase receptor type Z1 |
| *PTX3* | pentraxin 3 |
| *QKI* | QKI, KH domain containing RNA binding |
| *RAB31* | RAB31, member RAS oncogene family |
| *RAMP1* | receptor activity modifying protein 1 |
| *RAMP3* | receptor activity modifying protein 3 |
| *RASSF10* | Ras association domain family member 10 |
| *RESP18* | regulated endocrine specific protein 18 |
| *RFTN2* | raftlin family member 2 |
| *RNASE1* | ribonuclease A family member 1, pancreatic |
| *RPL7* | ribosomal protein L7 |
| *RSPO1* | R-spondin 1 |
| *RXRG* | retinoid X receptor gamma |
| *S100A10* | S100 calcium binding protein A10 |
| *S100A11* | S100 calcium binding protein A11 |
| *S100A16* | S100 calcium binding protein A16 |
| *S100B* | S100 calcium binding protein B |
| *SALL3* | spalt like transcription factor 3 |
| *SCD* | stearoyl-CoA desaturase |
| *SCNN1B* | sodium channel epithelial 1 beta subunit |
| *SDC3* | syndecan 3 |
| *SDK2* | sidekick cell adhesion molecule 2 |
| *SEMA3D* | semaphorin 3D |
| *SFRP4* | secreted frizzled related protein 4 |
| *SGPP2* | sphingosine-1-phosphate phosphatase 2 |
| *SH3PXD2A* | SH3 and PX domains 2A |
| *SHISA2* | shisa family member 2 |
| *SHISA9* | shisa family member 9 |
| *SKAP2* | src kinase associated phosphoprotein 2 |
| *SLC16A11* | solute carrier family 16 member 11 |
| *SLC16A4* | solute carrier family 16 member 4 |
| *SLC18A3* | solute carrier family 18 member A3 |
| *SLC25A43* | solute carrier family 25 member 43 |
| *SLC27A6* | solute carrier family 27 member 6 |
| *SLC29A3* | solute carrier family 29 member 3 |
| *SLC40A1* | solute carrier family 40 member 1 |
| *SLC44A3* | solute carrier family 44 member 3 |
| *SLC6A11* | solute carrier family 6 member 11 |
| *SLC6A15* | solute carrier family 6 member 15 |
| *SLC6A17* | solute carrier family 6 member 17 |
| *SLIT1* | slit guidance ligand 1 |
| *SLITRK6* | SLIT and NTRK like family member 6 |
| *SMAD9* | SMAD family member 9 |
| *SMOC1* | SPARC related modular calcium binding 1 |
| *SOCS3* | suppressor of cytokine signaling 3 |
| *SOX10* | SRY-box 10 |
| *SPARC* | secreted protein acidic and cysteine rich |
| *SPARCL1* | SPARC like 1 |
| *SPATS2L* | spermatogenesis associated serine rich 2 like |
| *SPON2* | spondin 2 |
| *STARD8* | StAR related lipid transfer domain containing 8 |
| *STC1* | stanniocalcin 1 |
| *STK32B* | serine/threonine kinase 32B |
| *STOM* | Stomatin |
| *SUCLG2* | succinate-CoA ligase GDP-forming beta subunit |
| *SULT1C4* | sulfotransferase family 1C member 4 |
| *SUSD2* | sushi domain containing 2 |
| *SYNC* | syncoilin, intermediate filament protein |
| *SYNPO* | Synaptopodin |
| *SYTL4* | synaptotagmin like 4 |
| *TACR1* | tachykinin receptor 1 |
| *TBC1D4* | TBC1 domain family member 4 |
| *TDRD9* | tudor domain containing 9 |
| *TFPI* | tissue factor pathway inhibitor |
| *TGFB2* | transforming growth factor beta 2 |
| *TGFBR3* | transforming growth factor beta receptor 3 |
| *TINCR* | TINCR ubiquitin domain containing |
| *TMEM132E* | transmembrane protein 132E |
| *TMEM163* | transmembrane protein 163 |
| *TMEM184A* | transmembrane protein 184A |
| *TMEM233* | transmembrane protein 233 |
| *TMEM255A* | transmembrane protein 255A |
| *TMEM51* | transmembrane protein 51 |
| *TMSB4X* | thymosin beta 4 X-linked |
| *TNFRSF19* | TNF receptor superfamily member 19 |
| *TPBG* | trophoblast glycoprotein |
| *TPPP3* | tubulin polymerization promoting protein family member 3 |
| *TRIB1* | tribbles pseudokinase 1 |
| *TRPM6* | transient receptor potential cation channel subfamily M member 6 |
| *TRPV2* | transient receptor potential cation channel subfamily V member 2 |
| *TSPAN11* | tetraspanin 11 |
| *TSPAN12* | tetraspanin 12 |
| *TSPAN6* | tetraspanin 6 |
| *TTR* | Transthyretin |
| *UGT8* | UDP glycosyltransferase 8 |
| *UST* | uronyl 2-sulfotransferase |
| *VCAM1* | vascular cell adhesion molecule 1 |
| *VCAN* | Versican |
| *VEPH1* | ventricular zone expressed PH domain containing 1 |
| *VSIR* | V-set immunoregulatory receptor |
| *VSTM4* | V-set and transmembrane domain containing 4 |
| *VWA1* | von Willebrand factor A domain containing 1 |
| *VXN* | Vexin |
| *WNT10A* | Wnt family member 10A |
| *WNT16* | Wnt family member 16 |
| *XKR7* | XK related 7 |
| *ZBTB7C* | zinc finger and BTB domain containing 7C |
| *ZFP3* | ZFP3 zinc finger protein |
| *ZIC2* | Zic family member 2 |
| *ZNF501* | zinc finger protein 501 |
| *ZNF558* | zinc finger protein 558 |
| *ZNF572* | zinc finger protein 572 |
| *ZNF578* | zinc finger protein 578 |
| *ZNF717* | zinc finger protein 717 |
| *ZNF835* | zinc finger protein 835 |

**Supplementary data 4:** List of the 488 downregulated genes in the ITM2B-mut ROs vs Iso-Ctrl ROs.

| **Gene Name** | **Description** |
|---|---|
| *ABCA7* | ATP binding cassette subfamily A member 7 |
| *ABCA8* | ATP binding cassette subfamily A member 8 |
| *ABCC5* | ATP binding cassette subfamily C member 5 |
| *ABHD12B* | abhydrolase domain containing 12B |
| *ABI3* | ABI family member 3 |
| *AC004151.1* | Rho GTPase activating protein 45 |
| *AC005551.1* | novel protein |
| *AC009779.3* | novel protein |
| *AC015802.6* | novel protein |
| *AC090004.1* | novel transcript |
| *AC139530.1* | phosphodiesterase 6G |
| *ACKR3* | atypical chemokine receptor 3 |
| *ACTN1* | actinin alpha 1 |
| *ADAMTS17* | ADAM metallopeptidase with thrombospondin type 1 motif 17 |
| *ADARB2* | adenosine deaminase RNA specific B2 (inactive) |
| *ADPRH* | ADP-ribosylarginine hydrolase |
| *ADRA1B* | adrenoceptor alpha 1B |
| *AFAP1L2* | actin filament associated protein 1 like 2 |
| *AGER* | advanced glycosylation end-product specific receptor |
| *AHI1* | Abelson helper integration site 1 |
| *AHRR* | aryl-hydrocarbon receptor repressor |
| *AKAP6* | A-kinase anchoring protein 6 |
| *AKR1C2* | aldo-keto reductase family 1 member C2 |
| *AKR1C3* | aldo-keto reductase family 1 member C3 |
| *AL032819.3* | uncharacterized LOC105371045 |
| *AL139142.2* | novel protein |
| *AL662820.1* | Small integral membrane protein 40 |
| *ALPK2* | alpha kinase 2 |
| *ALPK3* | alpha kinase 3 |
| *AMH* | anti-Mullerian hormone |
| *AMY2B* | amylase alpha 2B (pancreatic) |
| *ANK2* | ankyrin 2 |
| *ANKRD18A* | ankyrin repeat domain 18A |
| *ANKRD29* | ankyrin repeat domain 29 |
| *ANKRD33* | ankyrin repeat domain 33 |
| *ANKRD33B* | ankyrin repeat domain 33B |
| *ANKRD45* | ankyrin repeat domain 45 |
| *ARAP3* | ArfGAP with RhoGAP domain, ankyrin repeat and PH domain 3 |
| *ARHGAP10* | Rho GTPase activating protein 10 |
| *ARHGAP27* | Rho GTPase activating protein 27 |
| *ARHGAP32* | Rho GTPase activating protein 32 |
| *ARHGAP36* | Rho GTPase activating protein 36 |
| *ARHGAP44* | Rho GTPase activating protein 44 |
| *ARHGEF1* | Rho guanine nucleotide exchange factor 1 |
| *ARID5A* | AT-rich interaction domain 5A |
| *ARR3* | arrestin 3 |
| *ART5* | ADP-ribosyltransferase 5 |
| *ARTN* | Artemin |
| *ASB16* | ankyrin repeat and SOCS box containing 16 |
| *ASPDH* | aspartate dehydrogenase domain containing |
| *ATP2B2* | ATPase plasma membrane Ca2+ transporting 2 |
| *ATP6V0A4* | ATPase H+ transporting V0 subunit a4 |
| *B4GALT6* | beta-1,4-galactosyltransferase 6 |
| *BEGAIN* | brain enriched guanylate kinase associated |
| *BICDL1* | BICD family like cargo adaptor 1 |
| *BIRC7* | baculoviral IAP repeat containing 7 |
| *BMP1* | bone morphogenetic protein 1 |
| *BMPER* | BMP binding endothelial regulator |
| *BRICD5* | BRICHOS domain containing 5 |
| *C10orf95* | chromosome 10 open reading frame 95 |
| *C11orf87* | chromosome 11 open reading frame 87 |
| *C1orf226* | chromosome 1 open reading frame 226 |
| *C1QL3* | complement C1q like 3 |
| *C1QTNF1* | C1q and TNF related 1 |
| *C6orf132* | chromosome 6 open reading frame 132 |
| *C9orf135* | chromosome 9 open reading frame 135 |
| *CA2* | carbonic anhydrase 2 |
| *CACNA1A* | calcium voltage-gated channel subunit alpha1 A |
| *CACNA1S* | calcium voltage-gated channel subunit alpha1 S |
| *CACNA2D4* | calcium voltage-gated channel auxiliary subunit alpha2delta 4 |
| *CACNG2* | calcium voltage-gated channel auxiliary subunit gamma 2 |
| *CALN1* | calneuron 1 |
| *CAPN14* | calpain 14 |
| *CARTPT* | CART prepropeptide |
| *CATSPER2* | cation channel sperm associated 2 |
| *CC2D1A* | coiled-coil and C2 domain containing 1A |
| *CC2D2A* | coiled-coil and C2 domain containing 2A |
| *CCDC154* | coiled-coil domain containing 154 |
| *CCDC155* | coiled-coil domain containing 155 |
| *CCDC177* | coiled-coil domain containing 177 |
| *CCDC189* | coiled-coil domain containing 189 |
| *CCDC85A* | coiled-coil domain containing 85A |
| *CCKBR* | cholecystokinin B receptor |
| *CCNO* | cyclin O |
| *CDK5RAP3* | CDK5 regulatory subunit associated protein 3 |
| *CELF4* | CUGBP Elav-like family member 4 |
| *CEP120* | centrosomal protein 120 |
| *CEP164* | centrosomal protein 164 |
| *CEP170B* | centrosomal protein 170B |
| *CHN2* | chimerin 2 |
| *CHRNA2* | cholinergic receptor nicotinic alpha 2 subunit |
| *CHRNA4* | cholinergic receptor nicotinic alpha 4 subunit |
| *CHRNB3* | cholinergic receptor nicotinic beta 3 subunit |
| *CHRNE* | cholinergic receptor nicotinic epsilon subunit |
| *CIT* | citron rho-interacting serine/threonine kinase |
| *CKMT1A* | creatine kinase, mitochondrial 1A |
| *CKMT1B* | creatine kinase, mitochondrial 1B |
| *CLCNKB* | chloride voltage-gated channel Kb |
| *CLIC1* | chloride intracellular channel 1 |
| *CLRN1* | clarin 1 |
| *CLSTN2* | calsyntenin 2 |
| *CLUL1* | clusterin like 1 |
| *CMTM8* | CKLF like MARVEL transmembrane domain containing 8 |
| *CNGB1* | cyclic nucleotide gated channel beta 1 |
| *CNGB3* | cyclic nucleotide gated channel beta 3 |
| *COL11A2* | collagen type XI alpha 2 chain |
| *COL17A1* | collagen type XVII alpha 1 chain |
| *COL4A3* | collagen type IV alpha 3 chain |
| *COL4A4* | collagen type IV alpha 4 chain |
| *COL5A3* | collagen type V alpha 3 chain |
| *COL7A1* | collagen type VII alpha 1 chain |
| *COL8A1* | collagen type VIII alpha 1 chain |
| *COL9A2* | collagen type IX alpha 2 chain |
| *COL9A3* | collagen type IX alpha 3 chain |
| *COQ10A* | coenzyme Q10A |
| *CORO6* | coronin 6 |
| *CP* | Ceruloplasmin |
| *CPAMD8* | C3 and PZP like alpha-2-macroglobulin domain containing 8 |
| *CPNE6* | copine 6 |
| *CPNE7* | copine 7 |
| *CPT1B* | carnitine palmitoyltransferase 1B |
| *CRHBP* | corticotropin releasing hormone binding protein |
| *CRHR2* | corticotropin releasing hormone receptor 2 |
| *CRYGS* | crystallin gamma S |
| *CST8* | cystatin 8 |
| *CXCL6* | C-X-C motif chemokine ligand 6 |
| *CYP2E1* | cytochrome P450 family 2 subfamily E member 1 |
| *DAB2* | DAB adaptor protein 2 |
| *DCLK3* | doublecortin like kinase 3 |
| *DCST1* | DC-STAMP domain containing 1 |
| *DCST2* | DC-STAMP domain containing 2 |
| *DDC* | dopa decarboxylase |
| *DEF6* | DEF6 guanine nucleotide exchange factor |
| *DENND2C* | DENN domain containing 2C |
| *DHRS11* | dehydrogenase/reductase 11 |
| *DIO3* | iodothyronine deiodinase 3 |
| *DLGAP2* | DLG associated protein 2 |
| *DLGAP3* | DLG associated protein 3 |
| *DMTN* | dematin actin binding protein |
| *DNAJC5G* | DnaJ heat shock protein family (Hsp40) member C5 gamma |
| *DOC2A* | double C2 domain alpha |
| *DOCK10* | dedicator of cytokinesis 10 |
| *DOT1L* | DOT1 like histone lysine methyltransferase |
| *DPP4* | dipeptidyl peptidase 4 |
| *DPYSL3* | dihydropyrimidinase like 3 |
| *DQX1* | DEAQ-box RNA dependent ATPase 1 |
| *DRD1* | dopamine receptor D1 |
| *DRD2* | dopamine receptor D2 |
| *DUSP27* | dual specificity phosphatase 27, atypical |
| *DYNC1I1* | dynein cytoplasmic 1 intermediate chain 1 |
| *EGF* | epidermal growth factor |
| *EIF4A1* | eukaryotic translation initiation factor 4A1 |
| *EME2* | essential meiotic structure-specific endonuclease subunit 2 |
| *ENPP2* | ectonucleotide pyrophosphatase/phosphodiesterase 2 |
| *EPB41* | erythrocyte membrane protein band 4.1 |
| *EPB41L1* | erythrocyte membrane protein band 4.1 like 1 |
| *ERMAP* | erythroblast membrane associated protein (Scianna blood group) |
| *ESRRB* | estrogen related receptor beta |
| *ESYT3* | extended synaptotagmin 3 |
| *EXOC6* | exocyst complex component 6 |
| *EXTL1* | exostosin like glycosyltransferase 1 |
| *F2RL2* | coagulation factor II thrombin receptor like 2 |
| *FA2H* | fatty acid 2-hydroxylase |
| *FAAH2* | fatty acid amide hydrolase 2 |
| *FABP12* | fatty acid binding protein 12 |
| *FABP4* | fatty acid binding protein 4 |
| *FAIM* | Fas apoptotic inhibitory molecule |
| *FAM135B* | family with sequence similarity 135 member B |
| *FAM160B2* | family with sequence similarity 160 member B2 |
| *FAM163A* | family with sequence similarity 163 member A |
| *FAM169A* | family with sequence similarity 169 member A |
| *FAM95C* | family with sequence similarity 95 member C |
| *FCER1G* | Fc fragment of IgE receptor Ig |
| *FCHSD1* | FCH and double SH3 domains 1 |
| *FGF17* | fibroblast growth factor 17 |
| *FGF9* | fibroblast growth factor 9 |
| *FOSB* | FosB proto-oncogene, AP-1 transcription factor subunit |
| *FREM1* | FRAS1 related extracellular matrix 1 |
| *FRMPD4* | FERM and PDZ domain containing 4 |
| *FSCN2* | fascin actin-bundling protein 2, retinal |
| *FSIP2* | fibrous sheath interacting protein 2 |
| *FZD1* | frizzled class receptor 1 |
| *GABRD* | gamma-aminobutyric acid type A receptor delta subunit |
| *GABRG1* | gamma-aminobutyric acid type A receptor gamma1 subunit |
| *GAD1* | glutamate decarboxylase 1 |
| *GAD2* | glutamate decarboxylase 2 |
| *GALP* | galanin like peptide |
| *GALT* | galactose-1-phosphate uridylyltransferase |
| *GCGR* | glucagon receptor |
| *GFRA2* | GDNF family receptor alpha 2 |
| *GIPR* | gastric inhibitory polypeptide receptor |
| *GJA10* | gap junction protein alpha 10 |
| *GLYATL1* | glycine-N-acyltransferase like 1 |
| *GNRH1* | gonadotropin releasing hormone 1 |
| *GPR151* | G protein-coupled receptor 151 |
| *GPR158* | G protein-coupled receptor 158 |
| *GPR84* | G protein-coupled receptor 84 |
| *GREM2* | gremlin 2, DAN family BMP antagonist |
| *GRIA3* | glutamate ionotropic receptor AMPA type subunit 3 |
| *GRIA4* | glutamate ionotropic receptor AMPA type subunit 4 |
| *GRIN3A* | glutamate ionotropic receptor NMDA type subunit 3A |
| *GRK1* | G protein-coupled receptor kinase 1 |
| *GRK7* | G protein-coupled receptor kinase 7 |
| *GRM1* | glutamate metabotropic receptor 1 |
| *GRTP1* | growth hormone regulated TBC protein 1 |
| *GSAP* | gamma-secretase activating protein |
| *GUCA1A* | guanylate cyclase activator 1A |
| *GUCA1B* | guanylate cyclase activator 1B |
| *GUCA1C* | guanylate cyclase activator 1C |
| *HAPLN3* | hyaluronan and proteoglycan link protein 3 |
| *HECW1* | HECT, C2 and WW domain containing E3 ubiquitin protein ligase 1 |
| *HEG1* | heart development protein with EGF like domains 1 |
| *HGFAC* | HGF activator |
| *HIST1H4E* | histone cluster 1 H4 family member e |
| *HKDC1* | hexokinase domain containing 1 |
| *HR* | HR lysine demethylase and nuclear receptor corepressor |
| *HRC* | histidine rich calcium binding protein |
| *HSPA12A* | heat shock protein family A (Hsp70) member 12A |
| *HSPB3* | heat shock protein family B (small) member 3 |
| *HUNK* | hormonally upregulated Neu-associated kinase |
| *IGKV1OR2-108* | immunoglobulin kappa variable 1/OR2-108 (non-functional) |
| *IGLV1-40* | immunoglobulin lambda variable 1-40 |
| *IGSF1* | immunoglobulin superfamily member 1 |
| *IKBKB* | inhibitor of nuclear factor kappa B kinase subunit beta |
| *IL13RA1* | interleukin 13 receptor subunit alpha 1 |
| *IL1R1* | interleukin 1 receptor type 1 |
| *IMPA2* | inositol monophosphatase 2 |
| *INPP1* | inositol polyphosphate-1-phosphatase |
| *IQSEC3* | IQ motif and Sec7 domain 3 |
| *IRAK4* | interleukin 1 receptor associated kinase 4 |
| *JPH1* | junctophilin 1 |
| *KCNA4* | potassium voltage-gated channel subfamily A member 4 |
| *KCNAB3* | potassium voltage-gated channel subfamily A regulatory beta subunit 3 |
| *KCNJ12* | potassium voltage-gated channel subfamily J member 12 |
| *KCNJ3* | potassium voltage-gated channel subfamily J member 3 |
| *KCNK1* | potassium two pore domain channel subfamily K member 1 |
| *KHDRBS2* | KH RNA binding domain containing, signal transduction associated 2 |
| *KIAA1147* | KIAA1147 |
| *KLF9* | Kruppel like factor 9 |
| *KLHL1* | kelch like family member 1 |
| *KLHL41* | kelch like family member 41 |
| *KRTCAP2* | keratinocyte associated protein 2 |
| *KRTCAP3* | keratinocyte associated protein 3 |
| *LCNL1* | lipocalin like 1 |
| *LDLRAP1* | low density lipoprotein receptor adaptor protein 1 |
| *LGI2* | leucine rich repeat LGI family member 2 |
| *LGI3* | leucine rich repeat LGI family member 3 |
| *LIG4* | DNA ligase 4 |
| *LIMA1* | LIM domain and actin binding 1 |
| *LIPG* | lipase G, endothelial type |
| *LPL* | lipoprotein lipase |
| *LRFN2* | leucine rich repeat and fibronectin type III domain containing 2 |
| *LRIT3* | leucine rich repeat, Ig-like and transmembrane domains 3 |
| *LRRC39* | leucine rich repeat containing 39 |
| *LRTM2* | leucine rich repeats and transmembrane domains 2 |
| *LY6G5B* | lymphocyte antigen 6 family member G5B |
| *LY6G6C* | lymphocyte antigen 6 family member G6C |
| *MAN2A2* | mannosidase alpha class 2A member 2 |
| *MAP2* | microtubule associated protein 2 |
| *MAP3K19* | mitogen-activated protein kinase 19 |
| *MAP4K1* | mitogen-activated protein kinase 1 |
| *MAPKBP1* | mitogen-activated protein kinase binding protein 1 |
| *MARVELD1* | MARVEL domain containing 1 |
| *MCF2* | MCF.2 cell line derived transforming sequence |
| *MCF2L2* | MCF.2 cell line derived transforming sequence-like 2 |
| *MEGF11* | multiple EGF like domains 11 |
| *MERTK* | MER proto-oncogene, tyrosine kinase |
| *MGAT5B* | alpha-1,6-mannosylglycoprotein 6-beta-N-acetylglucosaminyltransferase B |
| *MLXIP* | MLX interacting protein |
| *MYBPHL* | myosin binding protein H like |
| *NAALAD2* | N-acetylated alpha-linked acidic dipeptidase 2 |
| *NAT16* | N-acetyltransferase 16 (putative) |
| *NBEAL2* | neurobeachin like 2 |
| *NCCRP1* | non-specific cytotoxic cell receptor protein 1 homolog (zebrafish) |
| *NEBL* | nebulette |
| *NEK10* | NIMA related kinase 10 |
| *NKX3-1* | NK3 homeobox 1 |
| *NME2* | NME/NM23 nucleoside diphosphate kinase 2 |
| *NMRK2* | nicotinamide riboside kinase 2 |
| *NMUR1* | neuromedin U receptor 1 |
| *NOS1AP* | nitric oxide synthase 1 adaptor protein |
| *NOX4* | NADPH oxidase 4 |
| *NPAS4* | neuronal PAS domain protein 4 |
| *NPM2* | nucleophosmin/nucleoplasmin 2 |
| *NPPC* | natriuretic peptide C |
| *NRIP3* | nuclear receptor interacting protein 3 |
| *NRSN1* | neurensin 1 |
| *NTRK1* | neurotrophic receptor tyrosine kinase 1 |
| *NTSR1* | neurotensin receptor 1 |
| *NUDT18* | nudix hydrolase 18 |
| *NXNL1* | nucleoredoxin like 1 |
| *NXPH2* | neurexophilin 2 |
| *OLAH* | oleoyl-ACP hydrolase |
| *ONECUT1* | one cut homeobox 1 |
| *ONECUT3* | one cut homeobox 3 |
| *OPN1LW* | opsin 1, long wave sensitive |
| *OR6B3* | olfactory receptor family 6 subfamily B member 3 |
| *OR6J1* | olfactory receptor family 6 subfamily J member 1 (gene/pseudogene) |
| *OSBP2* | oxysterol binding protein 2 |
| *OSBPL10* | oxysterol binding protein like 10 |
| *P2RY2* | purinergic receptor P2Y2 |
| *PCDH11Y* | protocadherin 11 Y-linked |
| *PCDH15* | protocadherin related 15 |
| *PCDHA11* | protocadherin alpha 11 |
| *PCDHB15* | protocadherin beta 15 |
| *PCDHB8* | protocadherin beta 8 |
| *PCDHGA3* | protocadherin gamma subfamily A, 3 |
| *PCDHGB4* | protocadherin gamma subfamily B, 4 |
| *PCDHGC4* | protocadherin gamma subfamily C, 4 |
| *PCSK2* | proprotein convertase subtilisin/kexin type 2 |
| *PCSK5* | proprotein convertase subtilisin/kexin type 5 |
| *PDE1B* | phosphodiesterase 1B |
| *PDE2A* | phosphodiesterase 2A |
| *PDE6A* | phosphodiesterase 6A |
| *PDLIM1* | PDZ and LIM domain 1 |
| *PDZK1* | PDZ domain containing 1 |
| *PEBP4* | phosphatidylethanolamine binding protein 4 |
| *PEX5L* | peroxisomal biogenesis factor 5 like |
| *PFKFB2* | 6-phosphofructo-2-kinase/fructose-2,6-biphosphatase 2 |
| *PGP* | phosphoglycolate phosphatase |
| *PHKA1* | phosphorylase kinase regulatory subunit alpha 1 |
| *PHOSPHO1* | phosphoethanolamine/phosphocholine phosphatase |
| *PHOX2A* | paired like homeobox 2A |
| *PILRA* | paired immunoglobin like type 2 receptor alpha |
| *PITPNM2* | phosphatidylinositol transfer protein membrane associated 2 |
| *PKD2L1* | polycystin 2 like 1, transient receptor potential cation channel |
| *PLA2G5* | phospholipase A2 group V |
| *PLA2G7* | phospholipase A2 group VII |
| *PLAAT1* | phospholipase A and acyltransferase 1 |
| *PLCXD2* | phosphatidylinositol specific phospholipase C X domain containing 2 |
| *PLD4* | phospholipase D family member 4 |
| *PLEKHD1* | pleckstrin homology and coiled-coil domain containing D1 |
| *PLEKHH1* | pleckstrin homology, MyTH4 and FERM domain containing H1 |
| *PLXNA2* | plexin A2 |
| *PMFBP1* | polyamine modulated factor 1 binding protein 1 |
| *POPDC2* | popeye domain containing 2 |
| *PPEF2* | protein phosphatase with EF-hand domain 2 |
| *PPP1R16B* | protein phosphatase 1 regulatory subunit 16B |
| *PPP1R1A* | protein phosphatase 1 regulatory inhibitor subunit 1A |
| *PPP4R4* | protein phosphatase 4 regulatory subunit 4 |
| *PRR16* | proline rich 16 |
| *PRSS51* | serine protease 51 |
| *PSD3* | pleckstrin and Sec7 domain containing 3 |
| *PTAFR* | platelet activating factor receptor |
| *PTER* | phosphotriesterase related |
| *PTH2R* | parathyroid hormone 2 receptor |
| *PVALB* | parvalbumin |
| *RAB11FIP4* | RAB11 family interacting protein 4 |
| *RAB27B* | RAB27B, member RAS oncogene family |
| *RAB38* | RAB38, member RAS oncogene family |
| *RAB41* | RAB41, member RAS oncogene family |
| *RAI14* | retinoic acid induced 14 |
| *RASGRF1* | Ras protein specific guanine nucleotide releasing factor 1 |
| *RASSF5* | Ras association domain family member 5 |
| *RDH12* | retinol dehydrogenase 12 |
| *RDH5* | retinol dehydrogenase 5 |
| *RDH8* | retinol dehydrogenase 8 |
| *REEP4* | receptor accessory protein 4 |
| *RELL2* | RELT like 2 |
| *RERGL* | RERG like |
| *RGL3* | ral guanine nucleotide dissociation stimulator like 3 |
| *RGS9* | regulator of G protein signaling 9 |
| *RGS9BP* | regulator of G protein signaling 9 binding protein |
| *RHO* | rhodopsin |
| *RIPOR3* | RIPOR family member 3 |
| *RLBP1* | retinaldehyde binding protein 1 |
| *RNASEK* | ribonuclease K |
| *RNF152* | ring finger protein 152 |
| *RP1L1* | RP1 like 1 |
| *RPH3A* | rabphilin 3A |
| *RRH* | retinal pigment epithelium-derived rhodopsin homolog |
| *RTBDN* | retbindin |
| *RUNX1T1* | RUNX1 translocation partner 1 |
| *RYR3* | ryanodine receptor 3 |
| *S100A4* | S100 calcium binding protein A4 |
| *SAG* | S-antigen visual arrestin |
| *SALL1* | spalt like transcription factor 1 |
| *SCAMP5* | secretory carrier membrane protein 5 |
| *SCART1* | scavenger receptor family member expressed on T cells 1 |
| *SCG3* | secretogranin III |
| *SCN5A* | sodium voltage-gated channel alpha subunit 5 |
| *SEC14L5* | SEC14 like lipid binding 5 |
| *SEC31B* | SEC31 homolog B, COPII coat complex component |
| *SERINC4* | serine incorporator 4 |
| *SERPINB1* | serpin family B member 1 |
| *SH2D4A* | SH2 domain containing 4A |
| *SH3KBP1* | SH3 domain containing kinase binding protein 1 |
| *SLC12A5* | solute carrier family 12 member 5 |
| *SLC12A7* | solute carrier family 12 member 7 |
| *SLC13A2* | solute carrier family 13 member 2 |
| *SLC18A2* | solute carrier family 18 member A2 |
| *SLC24A1* | solute carrier family 24 member 1 |
| *SLC24A2* | solute carrier family 24 member 2 |
| *SLC24A4* | solute carrier family 24 member 4 |
| *SLC25A34* | solute carrier family 25 member 34 |
| *SLC25A35* | solute carrier family 25 member 35 |
| *SLC26A6* | solute carrier family 26 member 6 |
| *SLC29A1* | solute carrier family 29 member 1 (Augustine blood group) |
| *SLC2A11* | solute carrier family 2 member 11 |
| *SLC2A13* | solute carrier family 2 member 13 |
| *SLC32A1* | solute carrier family 32 member 1 |
| *SLC35F3* | solute carrier family 35 member F3 |
| *SLC38A3* | solute carrier family 38 member 3 |
| *SLC39A5* | solute carrier family 39 member 5 |
| *SLC4A10* | solute carrier family 4 member 10 |
| *SLC4A5* | solute carrier family 4 member 5 |
| *SLC4A7* | solute carrier family 4 member 7 |
| *SLC4A8* | solute carrier family 4 member 8 |
| *SLC6A1* | solute carrier family 6 member 1 |
| *SLC6A6* | solute carrier family 6 member 6 |
| *SLC7A14* | solute carrier family 7 member 14 |
| *SLC7A6* | solute carrier family 7 member 6 |
| *SLC9C2* | solute carrier family 9 member C2 (putative) |
| *SMIM24* | small integral membrane protein 24 |
| *SMPD3* | sphingomyelin phosphodiesterase 3 |
| *SNCG* | synuclein gamma |
| *SNPH* | syntaphilin |
| *SNX29* | sorting nexin 29 |
| *SOCS2* | suppressor of cytokine signaling 2 |
| *SOSTDC1* | sclerostin domain containing 1 |
| *SOWAHA* | sosondowah ankyrin repeat domain family member A |
| *SOX7* | SRY-box 7 |
| *SPOCK3* | SPARC (osteonectin), cwcv and kazal like domains proteoglycan 3 |
| *SPSB2* | splA/ryanodine receptor domain and SOCS box containing 2 |
| *SPTBN5* | spectrin beta, non-erythrocytic 5 |
| *SRL* | sarcalumenin |
| *SSPO* | SCO-spondin |
| *SSTR1* | somatostatin receptor 1 |
| *ST6GALNAC2* | ST6 N-acetylgalactosaminide alpha-2,6-sialyltransferase 2 |
| *STAT4* | signal transducer and activator of transcription 4 |
| *STK35* | serine/threonine kinase 35 |
| *STK36* | serine/threonine kinase 36 |
| *STX16-NPEPL1* | STX16-NPEPL1 readthrough (NMD candidate) |
| *SULF1* | sulfatase 1 |
| *SYNPR* | synaptoporin |
| *SYT13* | synaptotagmin 13 |
| *TACR3* | tachykinin receptor 3 |
| *TAFA3* | TAFA chemokine like family member 3 |
| *TBC1D3L* | TBC1 domain family member 3L |
| *TCEAL6* | transcription elongation factor A like 6 |
| *TCF24* | transcription factor 24 |
| *TCIRG1* | T cell immune regulator 1, ATPase H+ transporting V0 subunit a3 |
| *TEPSIN* | TEPSIN adaptor related protein complex 4 accessory protein |
| *TEX45* | testis expressed 45 |
| *TFAP2B* | transcription factor AP-2 beta |
| *TFAP2C* | transcription factor AP-2 gamma |
| *TIAM2* | T cell lymphoma invasion and metastasis 2 |
| *TLCD2* | TLC domain containing 2 |
| *TLX2* | T cell leukemia homeobox 2 |
| *TMEM229B* | transmembrane protein 229B |
| *TMEM272* | transmembrane protein 272 |
| *TMEM61* | transmembrane protein 61 |
| *TMEM74* | transmembrane protein 74 |
| *TMPRSS9* | transmembrane serine protease 9 |
| *TNR* | tenascin R |
| *TP53AIP1* | tumor protein p53 regulated apoptosis inducing protein 1 |
| *TP53INP2* | tumor protein p53 inducible nuclear protein 2 |
| *TPM1* | tropomyosin 1 |
| *TRAJ48* | T cell receptor alpha joining 48 |
| *TRDN* | triadin |
| *TRH* | thyrotropin releasing hormone |
| *TRIM7* | tripartite motif containing 7 |
| *TRPC3* | transient receptor potential cation channel subfamily C member 3 |
| *TSPYL5* | TSPY like 5 |
| *TTLL6* | tubulin tyrosine ligase like 6 |
| *TUNAR* | TCL1 upstream neural differentiation-associated RNA |
| *U2AF1L4* | U2 small nuclear RNA auxiliary factor 1 like 4 |
| *UBASH3B* | ubiquitin associated and SH3 domain containing B |
| *UBE2QL1* | ubiquitin conjugating enzyme E2 Q family like 1 |
| *UCKL1* | uridine-cytidine kinase 1 like 1 |
| *UCP3* | uncoupling protein 3 |
| *UGCG* | UDP-glucose ceramide glucosyltransferase |
| *VANGL1* | VANGL planar cell polarity protein 1 |
| *VSTM2A* | V-set and transmembrane domain containing 2A |
| *VWA7* | von Willebrand factor A domain containing 7 |
| *WDR47* | WD repeat domain 47 |
| *WDR62* | WD repeat domain 62 |
| *WDR72* | WD repeat domain 72 |
| *WDR97* | WD repeat domain 97 |
| *WFDC10B* | WAP four-disulfide core domain 10B |
| *WSCD2* | WSC domain containing 2 |
| *XDH* | xanthine dehydrogenase |
| *XYLT1* | xylosyltransferase 1 |
| *YJEFN3* | YjeF N-terminal domain containing 3 |
| *ZDHHC11B* | zinc finger DHHC-type containing 11B |
| *ZMYND19* | zinc finger MYND-type containing 19 |
| *ZNF596* | zinc finger protein 596 |
| *ZPLD1* | zona pellucida like domain containing 1 |

